# Spatiotemporal characterization of the faecal virome in wild rodents from the United Kingdom

**DOI:** 10.64898/2026.12.08.771052

**Authors:** Luisa Páez-Triana, Elena Mather, Elise Ringwaldt, Aura Raulo, Iris Mair, Kathryn Else, Sarah Knowles, Laura Bergner, Barbara K. Mable, Christina L. Faust, Jayna Raghwani

**Affiliations:** School of Biodiversity, One Health and Veterinary Medicine, University of Glasgow, Glasgow, UK; Pathobiology and Population Sciences Department, Royal Veterinary College, Hawkshead, UK; Department of Biology, University of Oxford, UK; Institute of Ecology and Evolution & Institute of Immunology and Infection Research, School of Biological Sciences, University of Edinburgh, UK; MRC CoRE for Exposome Immunology, Lydia Becker Institute of Immunology and Inflammation, Faculty of Biology, Medicine & Health, University of Manchester, UK

**Keywords:** wild rodent, virome, community ecology, seasonality, United Kingdom

## Abstract

Wild rodents harbour diverse and dynamic viral communities, which include viruses relevant to human and animal health. Understanding the factors shaping their viromes is therefore an important step in disentangling virus and transmission ecology in wildlife populations. The composition of wild rodent viromes is influenced by several factors, including location, host community structure, and seasonality. However, most studies have focused on single host species, sites, or limited sampling periods, restricting our understanding of how these factors interact to shape wildlife viromes. To address these gaps, we investigated: (1) how viral diversity, abundance, and sharing are influenced by host species and geographic location; (2) the temporal structure of viral community composition; and (3) what the evolutionary relationships of the most abundant viruses suggest about patterns of viral spread and persistence. We collected faecal samples from 79 wild rodents (*Apodemus sylvaticus* and *Mus musculus*) across four UK locations, with longitudinal sampling at two sites to capture temporal and seasonal variation. Using a metagenomic and vOTU-based approach, we characterised vertebrate-associated viral communities across pooled samples. We identified 15 vertebrate-associated viral families, dominated by *Astroviridae*, *Coronaviridae*, and *Picornaviridae*, with the latter accounting for more than 90% of viral abundance in our dataset. Viral diversity and abundance varied markedly among sites, host species, and sampling timepoints. We detected seasonal clustering in virome composition, with marked turnover during the autumn–winter transition and notable gains and losses of viral taxa. These findings indicate that host species, geographic location, and season each contribute to structuring rodent virome composition, underscoring the value of multi-site, longitudinal sampling designs for capturing viral community dynamics in wildlife.

## 1. Introduction

Understanding viral communities (i.e. the virome) is complex, as multiple factors may shape the presence, abundance, and diversity of both pathogenic and non-pathogenic taxa (Wallace *et al*. 2025). The decreasing cost and increasing efficiency of high-throughput sequencing has enabled the description of viromes more effectively compared to classic virus detection methods (e.g. polymerase chain reaction - PCR) (Zhang YZ, Shi, and Holmes 2018). However, most virome studies have focused on characterising host-associated viral communities without considering the environmental and host-related factors that may influence virome community composition and diversity (Wille 2020, Harvey and Holmes 2022, Chang and Wille 2023). Understanding variation of the virome across populations, over time, and in different ecological frameworks (i.e. virome ecology (Wille 2020, Chang and Wille 2023)) is a prerequisite for forecasting viral responses to environmental variation, such as those caused by climate change and disease control measures (Anthony *et al*. 2015, Johnson, Roode De, and Fenton 2015, Bergner *et al*. 2020). However, virome ecology is still in its early stages (Wille 2020, Chang and Wille 2023).

Previous studies have shown that host phylogeny and environmental factors are important determinants of the virome composition across diverse wildlife hosts (Wallace *et al*. 2025). However, studies differ in which factors appear to be the key drivers of these patterns. For example, one study focusing on a single ecosystem and timepoint found host specificity in the faecal virome when comparing between wild waterbird orders in Australia (Wille *et al*. 2019). Another study comparing rodents, bats, and shrews in China found that host order was one of the most important factors influencing virome composition (Chen *et al*. 2023). In contrast, a study in bats in Peru suggested that host genetic distance was not the strongest predictor for viral community variation; instead, they identified a negative correlation between viral diversity and elevation gradients, proportion of adults, and food resources (Bergner *et al*. 2020). A further study found limited spatial structuring of faecal viral communities in bats, but identified latitudinal gradients and bat species richness as the strongest predictor of viral diversity (Peng *et al*. 2026). Together, these examples illustrate how processes and factors operating at multiple ecological scales, from host to landscape, can influence wildlife virome composition and diversity.

Additionally, virome studies are often cross-sectional, focusing on a single time point (but see (Chang and Wille 2023, Hill *et al*. 2023, Raghwani *et al*. 2023)). Populations change over time, with seasonality affecting host demography, social interactions, and behaviours (Rocha, Ribeiro, and Marinho-Filho 2017). Furthermore, seasonal variation in virus circulation is well documented across multiple hosts from targeted pathogen studies (Altizer *et al*. 2006, Fichet-Calvet *et al*. 2007, Amman *et al*. 2012); however, longitudinal virome studies remain limited. The few studies that exist suggest that viral communities can shift substantially over time; a year-long study in mute swans revealed marked changes in the abundance and prevalence of viral families between juvenile and adult individuals (Hill *et al*. 2023). Together, these findings suggest that multiple ecological processes contribute to virome assembly (e.g. host, location, time). However, most studies have examined these factors in isolation, limiting our understanding of how they interact (Wallace *et al*. 2025).

Rodents are an ideal study system for investigating how ecological factors shape viral communities, as they are highly responsive to environmental change (Wan *et al*. 2022). Furthermore, they are ubiquitous across a wide range of habitats, from woodlands to urbanised areas, making them ecologically important members of food webs, either as consumers or prey (Omkar 2021). Additionally, they are recognised as significant reservoirs of potentially zoonotic pathogens (Han, Kramer, and Drake 2016), including multiple viruses that cause important diseases of humans and domestic animals (Han *et al*. 2015, Han, Kramer, and Drake 2016). Notably, Han et al. (2015) found that 217 rodent species are known to harbour zoonotic diseases, and that among rodent reservoirs hosting a single pathogen, viruses were the most common (Han *et al*. 2015).

Despite growing interest in rodent-associated viruses, studies of virome ecology in rodents in the United Kingdom remain limited. One study investigated SARS-CoV-2 exposure and broader viral diversity in *Rattus norvegicus* and *Apodemus sylvaticus* from Liverpool using metagenomic sequencing, PCR screening, and serology (Fisher *et al*. 2023). Another study characterized viral communities of three common rodent species (*A. sylvaticus*, *A. flavicollis,* and *Clethrionomys glareolus*) during a yearlong study in Oxfordshire (Raghwani *et al*. 2023), showing that most rodent-associated viral taxa were transient and changed in abundance and composition over time. While these studies provide important initial insights, the extent to which the virome composition varies geographically, and how host, spatial and temporal factors jointly shape viral communities is poorly understood.

Identifying factors shaping host viromes is also important for extending epidemiological frameworks that have traditionally focused on single pathogens to entire viral communities, and for understanding interactions within these communities and with the host (Chang and Wille 2023). To address these gaps, we characterised viral communities from two widespread UK wild rodent species, the house mice (*Mus musculus domesticus*) and the wood mice (*Apodemus sylvaticus*) using non-invasively collected faecal samples from ongoing wild rodent trapping studies. Specifically, we asked: (1) how do viral diversity, abundance, and sharing vary with rodent species and sites?; (2) how does virome composition change over time, and is there evidence of seasonal turnover?; and (3) what do the phylogenetic relationships of the most abundant viruses suggest about patterns of viral spread and persistence?

## 2. Materials and Methods

### 2.1 Study population

Live capture of rodents was performed in four different locations across the United Kingdom, and at different timepoints for two of the sites (Table 1). For the woodland sites (WrEN sites in Scotland and Wytham Woods in England), wood mouse (*Apodemus sylvaticus*) was the dominant species captured, but one pool from Wytham Woods (Jan-Mar 2022) included a yellow-necked mouse (*Apodemus flavicollis*) individual and another (Nov-Dec 2021) included a bank vole (*Clethrionomys glareolus*). However, previous investigations in Wytham Woods have shown that the different species in this woodland share similar viral communities (Raghwani *et al*. 2023). Skokholm Island and the Isle of May are inhabited only by feral populations of house mice (*Mus musculus domesticus*). Samples used for this study in Skokholm Island were randomly selected from two time periods (Apr-May and Sep-Oct). The specific traps, settings, location, method of preservation, and timepoints (single or multiple) for each location can be found in Supplementary Table 1. For each location, faecal pellets were collected from the traps using tweezers. The tweezers were clean with either bleach or 1% Virkon (Antec International Limited, United Kingdom) between traps. The samples were then flash-frozen or stored in RNA/DNA Shield (R1100-1L, Zymo Research, United States) was added to preserve viral RNA. Samples were sent to the University of Glasgow on dry ice and stored at -80 C°. All laboratory processing was performed in a Containment Level 2 laboratory (CL2) in a Biological Safety Cabinet Class II (BSC II) at the University of Glasgow.

**Table 1.**
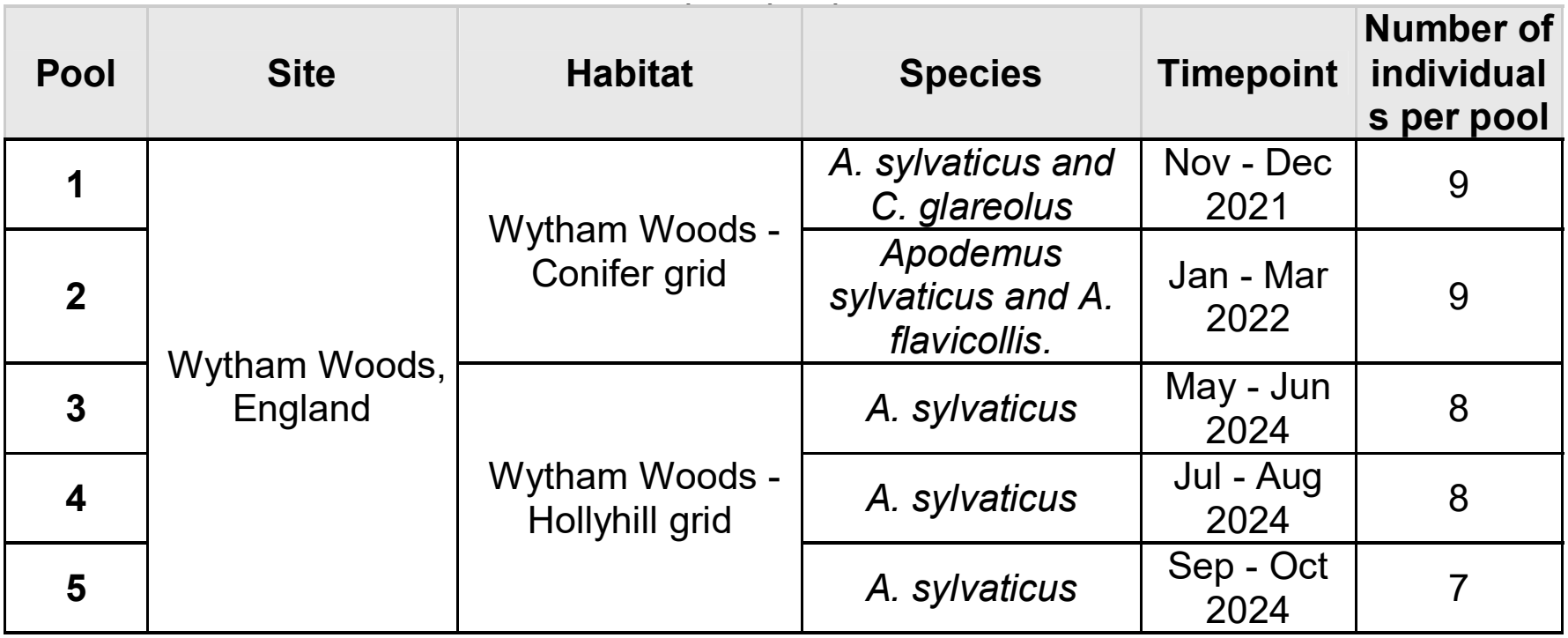
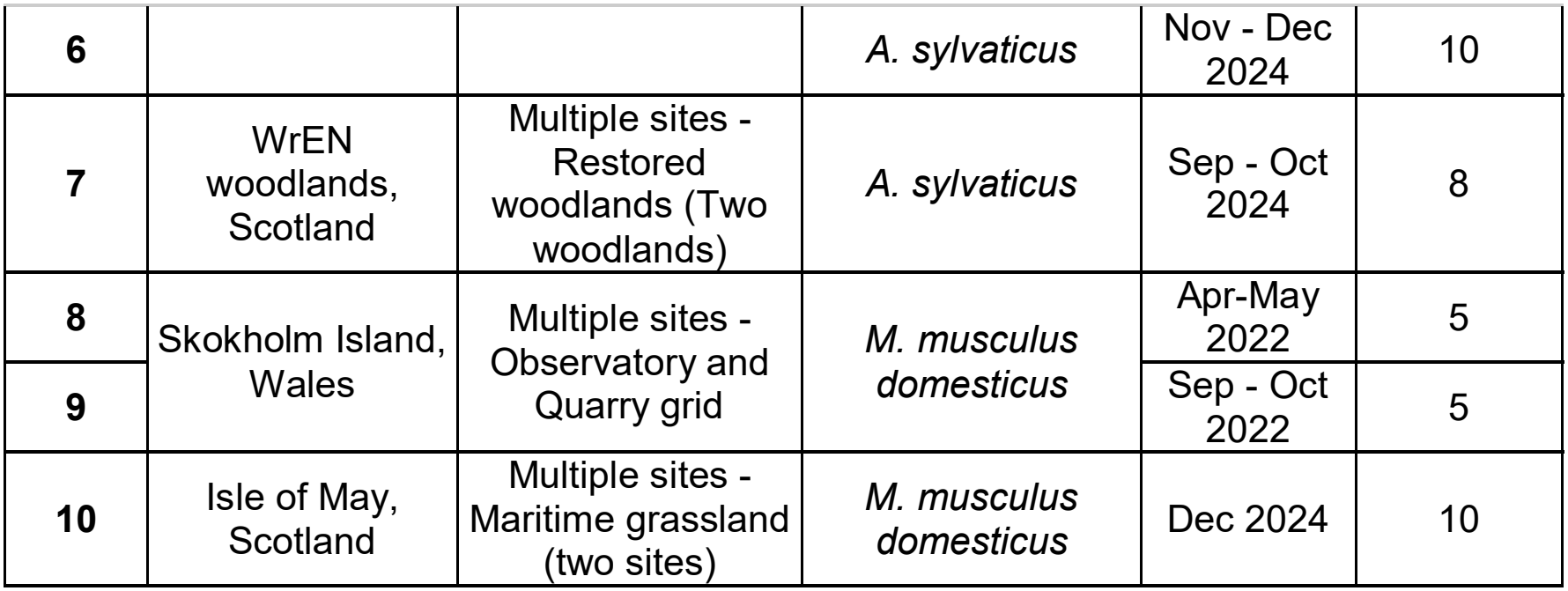
Information for each sample set including location, rodent species, timepoint and the number of individuals that were sampled per pool.

| **Pool** | **Site** | **Habitat** | **Species** | **Timepoint** | **Number of individuals per pool** |
|---|---|---|---|---|---|
| **1** | Wytham Woods, England | Wytham Woods - Conifer grid | *A. sylvaticus and C. glareolus* | Nov - Dec 2021 | 9 |
| **2** |  |  | *Apodemus sylvaticus and A. flavicollis.* | Jan - Mar 2022 | 9 |
| **3** |  | Wytham Woods - Hollyhill grid | *A. sylvaticus* | May - Jun 2024 | 8 |
| **4** |  |  | *A. sylvaticus* | Jul - Aug 2024 | 8 |
| **5** |  |  | *A. sylvaticus* | Sep - Oct 2024 | 7 |
| **6** |  |  | *A. sylvaticus* | Nov - Dec 2024 | 10 |
| **7** | WrEN woodlands, Scotland | Multiple sites - Restored woodlands (Two woodlands) | *A. sylvaticus* | Sep - Oct 2024 | 8 |
| **8** | Skokholm Island, Wales | Multiple sites - Observatory and Quarry grid | *M. musculus domesticus* | Apr-May 2022 | 5 |
| **9** |  |  |  | Sep - Oct 2022 | 5 |
| **10** | Isle of May, Scotland | Multiple sites - Maritime grassland (two sites) | *M. musculus domesticus* | Dec 2024 | 10 |

### 2.2 RNA extraction and sequencing

Each faecal sample from a single rodent individual was extracted using a protocol enables detection of both RNA viruses and transcripts of DNA viruses. Briefly, approximately 40 mg of each sample was first suspended in a 1:10 ratio of RNA/DNA Shield Buffer (R1100-1L, Zymo Research, United States), vortexed for at least 30 seconds until fully homogenized, and incubated overnight at room temperature. The following day, the supernatant was passed through a 0.45 μm pore size filter to remove bacteria and host cells (Lewandowska *et al*. 2017). Viral RNA was extracted using the Zymo Quick Viral RNA Extraction Kit (Cambridge BioScience, R1035) with an added DNase treatment step, following the manufacturer’s recommendations. To assess RNA quantity and quality, Qubit™ RNA High Sensitivity (HS) assays and a NanoDrop spectrophotometer (Cat: ND-2000, ThermoFisher Scientific, United States) were used. If samples were below quality thresholds (260/230 < 1.8 and 260/280 < 1.5), then they were run through an RNA Clean and Concentrator-5 kit (Cambridge BioScience, R1014), skipping the DNase treatment, as it had been applied during initial extraction. Samples with sufficient quality and quantity were then pooled with equal volumes by timepoint of collection and site, for a total of 10 pools overall (Table 1). Pooled samples were sent to Biomarker Technologies (BMK; Cheshire, United Kingdom) for library preparation with double rRNA depletion and sequencing on an Illumina NovaSeq X paired-end 150pb platform, generating approximately 30 million paired-end reads (9 Gb) per pool.

### 2.3 Assembly of contigs and quality control filtering

The bioinformatic analysis was conducted following an established pipeline (Raghwani *et al*. 2023). The reads were filtered to remove adaptors and low-quality bases with Cutadapt v. 5.2 (Martin 2011) using quality scores ≥30 and read length > 45 bp. Contig construction was performed using a de novo assembly with MEGAHIT v. 1.2.9 (Li *et al*. 2015), using default parameters. To obtain only viral contigs, the taxonomic assignment was performed using Dimond v. 2.1.1 (Buchfink, Xie, and Huson 2014) with an e-value cutoff of <10^-5^ against the non-redundant NCBI RefSeq viral database (NCBI Resource Coordinators, 2018; downloaded 15^th^ April 2025). To calculate read counts, an iterative mapping of reads against all viral contig sequences was performed using Bowtie2 v. 2.5.4 (Langmead and Salzberg 2012) and SAMtools v. 1.22.1 (Danecek *et al*. 2021). This last mapping step allowed the reads to be assigned to contigs regardless of the sample from which the contig was originally assembled.

To ensure that the contigs used in the downstream analysis had sufficient and consistent sequencing coverage, we applied three filters to exclude potentially spurious contigs using the following criteria: 1) average read depth per contig was below 3 and minimum per-site coverage was zero reads; 2) contig length was less than 200 bp; and 3) read abundance with fewer than 1 read per 10 million. Viral read abundance was then normalized by dividing the number of reads by the total number of reads in each pool and the number of individuals per pool.

All downstream analyses were performed in R v. 4.3.3 (R Core Team 2025). To determine if the sampling effort and protocol allowed us to capture the majority of the viral families and genera present, we generated rarefaction curves using the packages dplyr (Wickham *et al*. 2026) and vegan (Oksanen *et al*. 2013), which were visualised using ggplot2 (Wickham 2008).

### 2.4 Viral genera sharing and changes in read abundance between sites and rodent species

To determine potential host associations, each viral genus identified in our study was cross-referenced against a curated database (Table S2) containing known host associations per viral genera (i.e. vertebrate-, invertebrate-, bacteria-, or plant-associated). To identify patterns of viral genera shared between sites and rodent species, the package UpSetR (Conway, Lex, and Gehlenborg 2017) was used to compare intersections separately for each host-association group. We examined changes in viral abundance and viral community composition using normalized read abundance and reads per million (RPM) values. To identify possible groupings between sites and species, Principal Coordinates Analysis (PCoA) was performed on genus-level RPM values using Bray-Curtis distances with the R package vegan (Oksanen *et al*. 2013). This analysis was accompanied by a permutational multivariate analysis of variance (PERMANOVA) test and a dispersion test (Marti Anderson’s PERMDISP2) to assess if the statistical significance could be driven by variation within-group.

### 2.5 Analysis of viral diversity and networks across sites and rodent species

To examine whether viral diversity varies across sites and rodent species, we used viral operational taxonomic units (vOTUs), following the approach from Arnold et al. (2026). This protocol allowed for more fine-scale analyses of viral diversity and virus sharing across samples than would be possible at the genus level, given the limitations of species-level taxonomic assignment arising from incomplete or uncertain data on viral species (e.g. partial genomes, uncharacterised within-species genetic diversity). Briefly, all contigs were grouped based on genus-level assignments. Next, each grouping was clustered based on percentage sequence identity using the program mmseqs2 (Mirdita, Steinegger, and Söding 2019, Arnold *et al*. 2026). A sensitivity analysis was undertaken to assess how thresholds for vOTU sequence identity and length affected estimates of viral diversity from metagenomic data. We performed the analysis at 80%, 85%, 90%, 95%, and 97% sequence similarity and over varying contig length thresholds (≥200 bp, ≥500 bp, and ≥1000 bp). Clusters containing contigs from the same pooled sample were grouped as a single vOTU.

Focusing on the vertebrate associated viral genera, the number of unique and shared vOTUs between sites and rodent species was evaluated using the UpSet package (Conway, Lex, and Gehlenborg 2017). “Unique” was defined as vOTUs identified in only one pool. Beta diversity analysis using Principal Coordinates Analysis (PCoA) using Jaccard dissimilarity with Lingoes correction was performed to identify grouping patterns based on rodent species and/or site with R packages vegan (Oksanen *et al*. 2013) and ape (Paradis, Claude, and Strimmer 2004). PCoA was performed across all combinations of contig length and percentage sequence identity thresholds to evaluate the sensitivity of the viral community composition. To assess differences in vOTU composition between sites and rodent species, a permutational multivariate analysis of variance (PERMANOVA) test was performed. To evaluate if any significant differences could be driven by variation in within-group dispersion, a multivariate dispersion test was used (Marti Anderson’s PERMDISP2). A network analysis was conducted using igraph (Csardi and Nepusz 2006) to visualise the sharing patterns of vOTUs between sites, rodent species, and timepoints.

### 2.6 Quantifying the temporal dynamics of Skokholm Island and Wytham Woods at the genus and vOTU levels

To evaluate changes in faecal viromes over time at the genus level, the presence/absence of vertebrate-associated viral genera was determined based on RPM values greater than 0.1. In the two populations characterised at multiple time-points, *M. musculus domesticus* on Skokholm Island and *A. sylvaticus* in Wytham Woods, temporal persistence of viruses was characterised by calculating the number of timepoints at which each viral genus was present. In Wytham Woods, temporal turnover patterns were evaluated by comparing the presence of each genus between consecutive timepoints. This was not done for Skokholm Island since we only had two sample points. Each viral genus was classified as “maintained” if it was present at both timepoints, “lost” if it was absent in the following timepoint, or “gained” if it was initially absent and then present at the next timepoint. This process was repeated across all six timepoints to determine occurrence patterns.

To visualise possible temporal patterns in vertebrate associated vOTU presence/absence across the multiple time points from Wytham Woods, we performed a hierarchical clustering analysis, using a binary matrix of presence/ absence of each vOTU in each pool. Jaccard similarity was used in this case to quantify differences in vOTU composition between pools, and clustering was performed with complete linkage (Legendre and Legendre 2012). This approach groups pools according to similar viral vOTU composition, based on shared and non-shared vOTUS. The results were visualized in a heatmap generated with the pheatmap package in R (Kolde 2025). This was performed for each contig length threshold and percentage sequence identity threshold to check for changes depending on the initial filtering options in the vOTU construction.

### 2.7 Phylogenetic analysis of Cardiovirus, Sapelovirus and Betacoronavirus

We performed phylogenetic analyses focusing on the genera *Cardiovirus* (family *Picornaviridae*), *Sapelovirus* (family *Picornaviridae*), and *Betacoronavirus* (family *Orthocoronaviridae*). These genera were selected as examples of the viral families with the highest relative abundance among samples. Contigs with at least 50% of the typical genome length for these genera were selected for further analysis; *Cardiovirus* and *Sapelovirus* contigs were ∼4,000 bp and the *Betacoronavirus* contig was ∼15,000 bp. The length of the contigs obtained for phylogenetic analysis can be found in the Supplementary information (Table S4). For each genus, open reading frames were identified using Prodigal v2.6.3 (Hyatt *et al*. 2010). Based on availability of sequences in public databases, the gene RdRp (RNA-dependent RNA polymerase) was used for *Cardiovirus* and *Sapelovirus*, the gene VP1 was also used for *Cardiovirus* and the gene ORF1ab was used for *Betacoronavirus*. For *Cardiovirus* and *Sapelovirus,* available protein sequences from NCBI Viruses were downloaded (using the genus as the taxonomy query, downloaded 22nd of Jan 2026). However, due to the high number of sequences available for *Betacoronavirus*, the sequences were downloaded using the filter “Has proteins” as “ORF1ab polymerase” and “Nucleotide completeness” as “complete”, in NCBI Viruses database (downloaded 1st of July 2026). CD-HIT v.4.8.1 (Fu *et al*. 2012) was used to reduce redundancy and remove highly similar sequences from the downloaded dataset, with a 95% amino acid identity threshold and a word size of 5. Multiple sequence alignments were performed with MAFFT v7.525 (Katoh *et al*. 2002) for each genus, and phylogenetic trees were constructed using a maximum-likelihood approach implemented in IQ-TREE v 3.0.1 (Minh *et al*. 2020), applying ModelFinder to identify the best-fitting amino acid substitution model. To assess confidence in branching relationships 1,000 bootstrap pseudoreplicates were performed. Trees were visualized in iTOL (Letunic and Bork 2019) and midpoint rooted.

## 3. Results

### 3.1 Assembly of contigs and quality control filtering

A total of 647,557,484 reads were obtained across all the samples (MEAN=64,755,748 reads per sample, SD=466,837.1211). Assessment of the most appropriate depth (sequence coverage) threshold (Figure S2) showed that using a minimum of three reads per position allowed us to keep a good proportion of contigs while ensuring adequate coverage. With this filter, we lost only an average of 0.1% of the reads per sample. With the final filter (contig length > 200 bp and at least 1 read per 10 million), 11,135 viral contigs were identified and the proportion of viral reads per pool ranged between 2.3% and 11.9% (Figure S1). The species accumulation curves (Figure S3) showed a continuous increase in viral richness (total and vertebrate-associated; Figures S3A and S3B, respectively) without reaching a plateau. This trend was especially evident for *M. musculus* (Figures S3C and S3D), suggesting that further sampling for this species would likely increase the viral diversity.

### 3.2 Viral genera sharing and changes in read abundance between sites and rodent species

Of the viral contigs identified, 4035 (36%) were assigned to a host category (vertebrate-, plant-, bacteria- and invertebrate-associated viruses); the remaining unassigned viral contigs were not considered for further analysis. Vertebrate-associated viruses (n=214 contigs) showed the highest proportion of genera shared across all sites (n=9), while other host-associated viruses shared between 2 to 4 genera. Vertebrate-associated viruses had between 0 to 3 unique genera per location (Figure 1A); in contrast, plant- and bacteria-associated viruses corresponded to a higher number of unique genera per location (n=7 and 10, respectively). Integrating pools by rodent species (*A. sylvaticus*, including samples containing a single individual of another rodent species; and *M. musculus*), we found 12 shared and 4 unique genera to each rodent species (Figure 1B). The analysis was re-run excluding the pools that contained non-*A. sylvaticus* individuals, but no differences were found in the number of shared and unique genera between rodent species.

**Figure 1.**
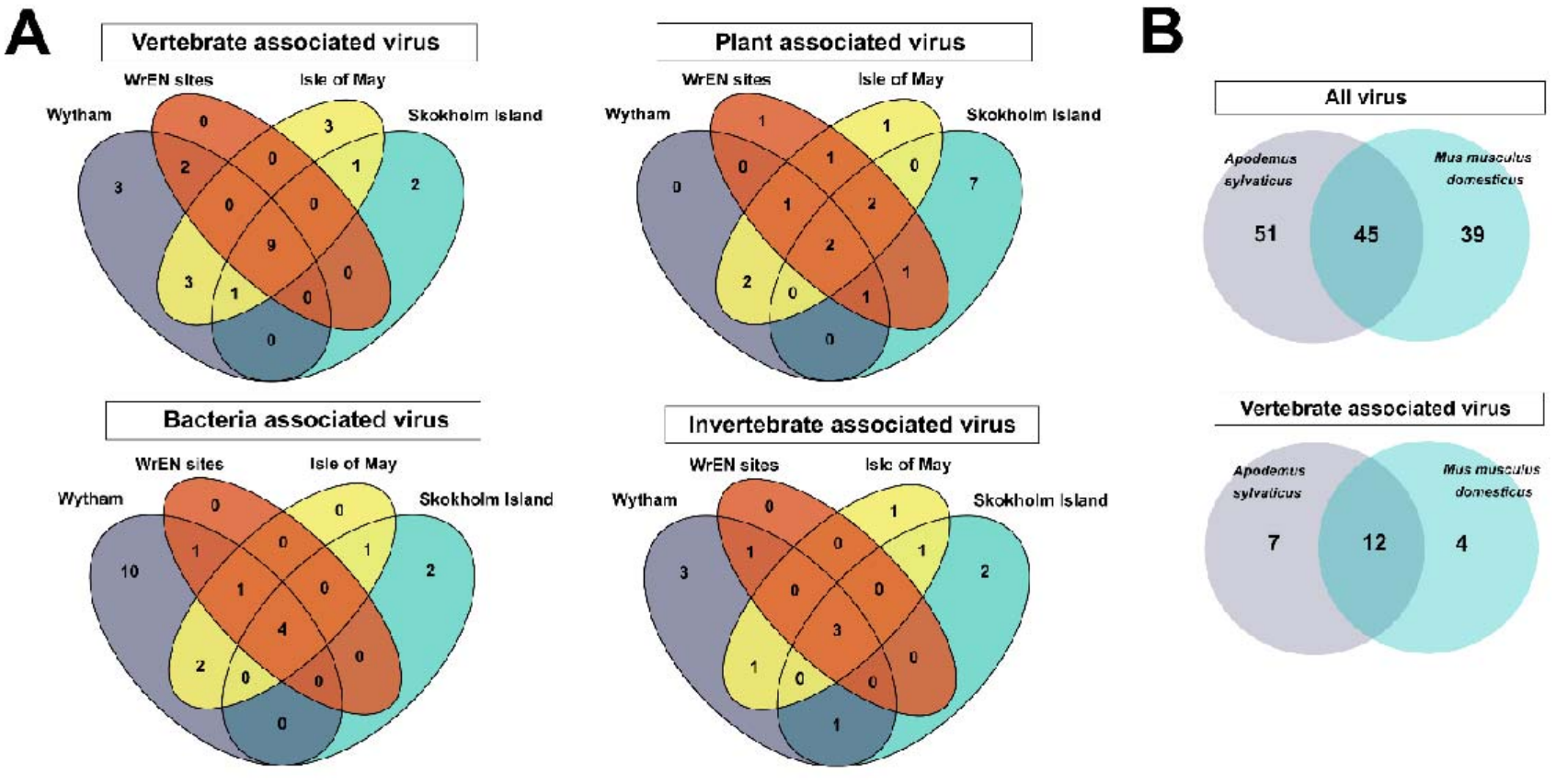
Summary of virus genera detected across sites and rodent species. Number of viral genera distributed across (A) sites by each viral host group classification’ and (B) rodent species for all and vertebrate-associated viruses.

Across all viral families, *Picobirnaviridae* had the highest read abundance (Figure S4, Table S3), with relative abundances ranging from 19% to 94% per pool. The only exception was one pool from July–August in Wytham Woods, where *Astroviridae* showed the highest abundance (59%). Other families commonly found at high abundance across pools included *Coronaviridae*, *Fiersviridae*, *Mitoviridae*, *Narnaviridae*, *Picornaviridae*, *Solinviviridae*, *Spinareoviridae* and *Tombusviridae*.

For the vertebrate-associated viruses (Figure 2A), the ten families with the highest abundances were: *Adenoviridae*, *Astroviridae*, *Caliciviridae*, *Coronaviridae*, *Phenuiviridae*, *Picornaviridae*, *Retroviridae*, *Sedoreoviridae*, *Spinareoviridae*, and *Nodaviridae*. However, all pools showed clear dominance of one to three families, with the other vertebrate-associated families contributing less than 12% of mapped reads. Both sample sets from Skokholm Island (Apr-May and Sep-Oct) showed a strong dominance of *Picornaviridae*, with relative abundances between 78% and 98%. In contrast, the Isle of May had a higher abundance of *Coronaviridae* (64%), with *Picornaviridae* being the second most abundant family (34%). Scottish WrEN sites had three dominant families: *Astroviridae* (43%), *Picornaviridae* (23%), and *Coronaviridae* (20%). Finally, Wytham Woods exhibited a clear dominance of *Astroviridae* (21–79%) and *Picornaviridae* (8–74%), although the most abundant family varied by time point. Two time points from the Wytham Woods also showed elevated abundances of *Coronaviridae*, September–October 2024 (27%) and November–December 2024 (11%).

**Figure 2.**
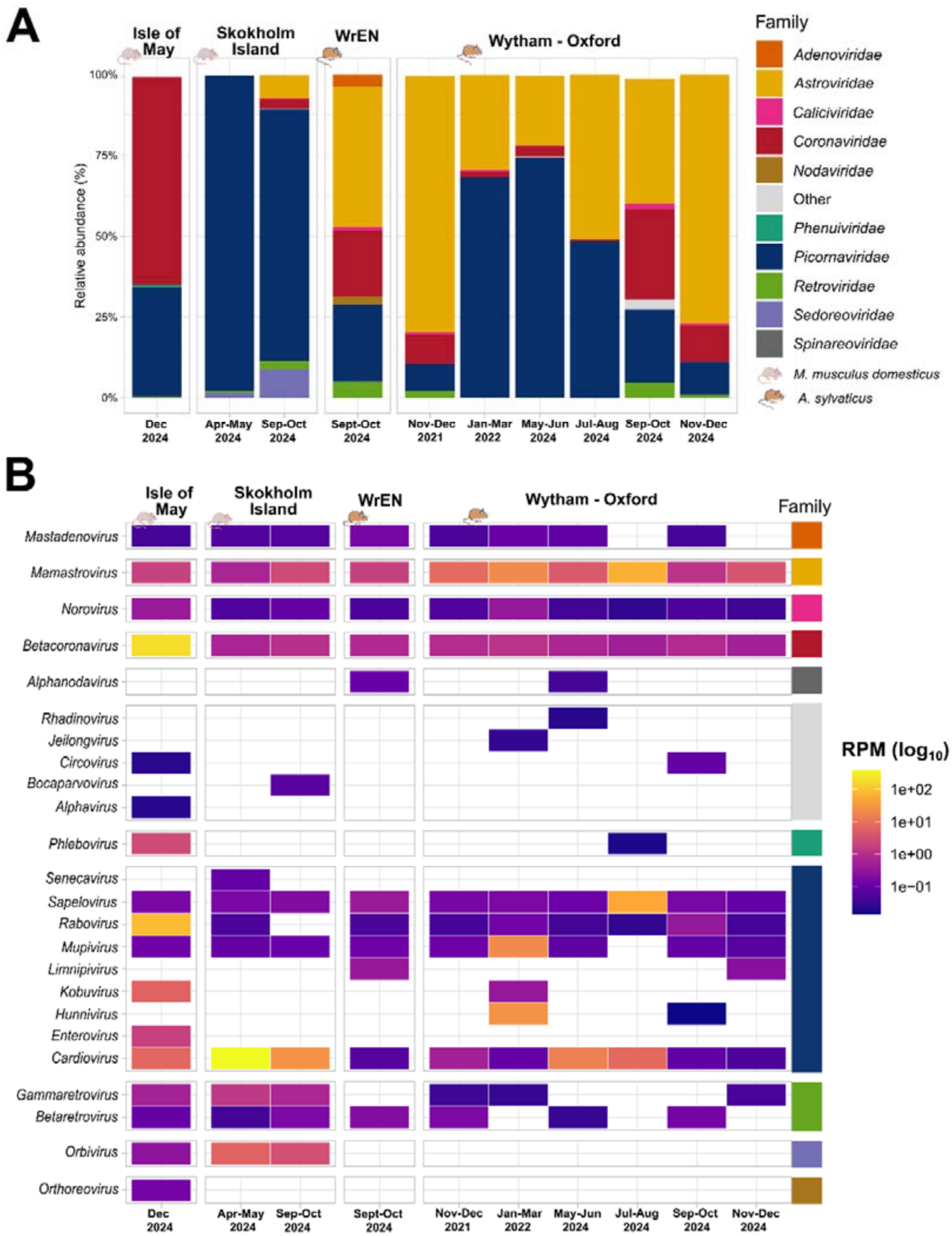
Spatial and temporal patterns of vertebrate-associated viruses across space and time. Variation in read abundance of vertebrate-associated viruses at the: family level (A) and genus level (B), grouped and coloured by viral family. Rodent illustrations downloaded from Open Science Art (Kissinger, 2024).

Most detected families comprised a single genus (Figure 2B), whereas for *Picornaviridae*, nine different genera were detected, with the highest abundances recorded for: *Cardiovirus*, *Sapelovirus*, *Rabovirus*, and *Hunnivirus*. Some genera were consistently present across all sites, species, and time points, showing only small variations in abundance: *Mamastrovirus*, *Norovirus*, *Betacoronavirus*, *Cardiovirus*, and *Sapelovirus*. Notably, *Betacoronavirus* exhibited a substantially higher read abundance in Isle of May compared to the other sites, while *Cardiovirus* was especially abundant on Skokholm Island (at both time points). Other genera were present across all sites but not at every time point. For example, *Rabovirus* was absent in the Sep-Oct pool from Skokholm Island; *Betaretrovirus* appeared in three of the six time points in Wytham Woods; and *Mupivirus* was absent across July–August 2024 in Wytham Woods. Other genera (e.g. *Alphadenovirus, Orbovirus*) were present in only one rodent species. On the other hand, the least abundant genera tended to occur at only one location or at a limited number of time points. Altogether, these observations show that although some genera are ubiquitous, there are still subtle shifts in the abundance of vertebrate-associated viruses among sites and rodent species.

The PCoA of read abundance of the vertebrate-associated genera (Figure S5) showed a small distinction in the y-axis between *M. musculus* pools (Skokholm Island and Isle of May). In contrast, this was not the case for *A. sylvaticus* pools, as the WrEN pool clustered with some of the Wytham pools. However, results from PERMANOVA showed no significant difference (p=0.109) between sites, while the dispersion test identified the site as a significant variable (p=0.001). This indicates that there is more variability within some locations than others. In comparison, PERMANOVA found species was a significant factor (p=0.047), while the dispersion test did not (p=0.643). However, it is important to note that the number of pooled samples limits our statistical analysis and the sites and species are confounded.

### 3.3 Analysis of diversity and networks across sites and rodent species

The number of vOTUs (both vertebrate-associated and all viruses) increased with higher identity thresholds; however, the change was not substantial, with a maximum difference of approximately 10 vOTUs between the lowest and highest thresholds (Figure S6 and S7). In contrast, contig length had a much stronger effect on the number of vOTUs detected, with higher length thresholds substantially reducing the number of vOTUs and even resulting in some sample pools having no vertebrate-associated vOTUs at all.

Comparing pools by rodent species (*A. sylvaticus*, including pools containing a single individual of another rodent species, and *M. musculus)*, the highest number of unique vertebrate-associated vOTUs (n=39) was found for *A. sylvaticus* (Figure 3A). In contrast, less than half that number was identified as unique in *M. musculus* (n=20). However, this observation could be biased by the fact that the number of pools for *A. sylvaticus* (n=6) was higher than for *M. musculus* (n=3). Nevertheless, only 14 vOTUs were shared between the two rodent species, which belonged to four genera *Mastadenovirus*, *Orbivirus*, *Orthoreovirus* and *Gammaretrovirus*. The analysis was repeated excluding the timepoints at Wytham Woods that contained non-*A. sylvaticus* individuals (FigureS8), resulting in a reduction in the number of unique *A. sylvaticus* viral genera (n=34) and shared between the two species (n=9), alongside of an increase in genera unique to *M. musculus* (n=25). Approximately 78% of the vertebrate-associated vOTUs were unique to a single site, and two were shared across all sites (Figure 3B). The highest number of unique vOTUs was observed at Wytham Woods (n=36), although it should be noted that the sample size at this location was larger compared to Skokholm Island, Scottish WrEn sites, and the Isle of May.

**Figure 3.**
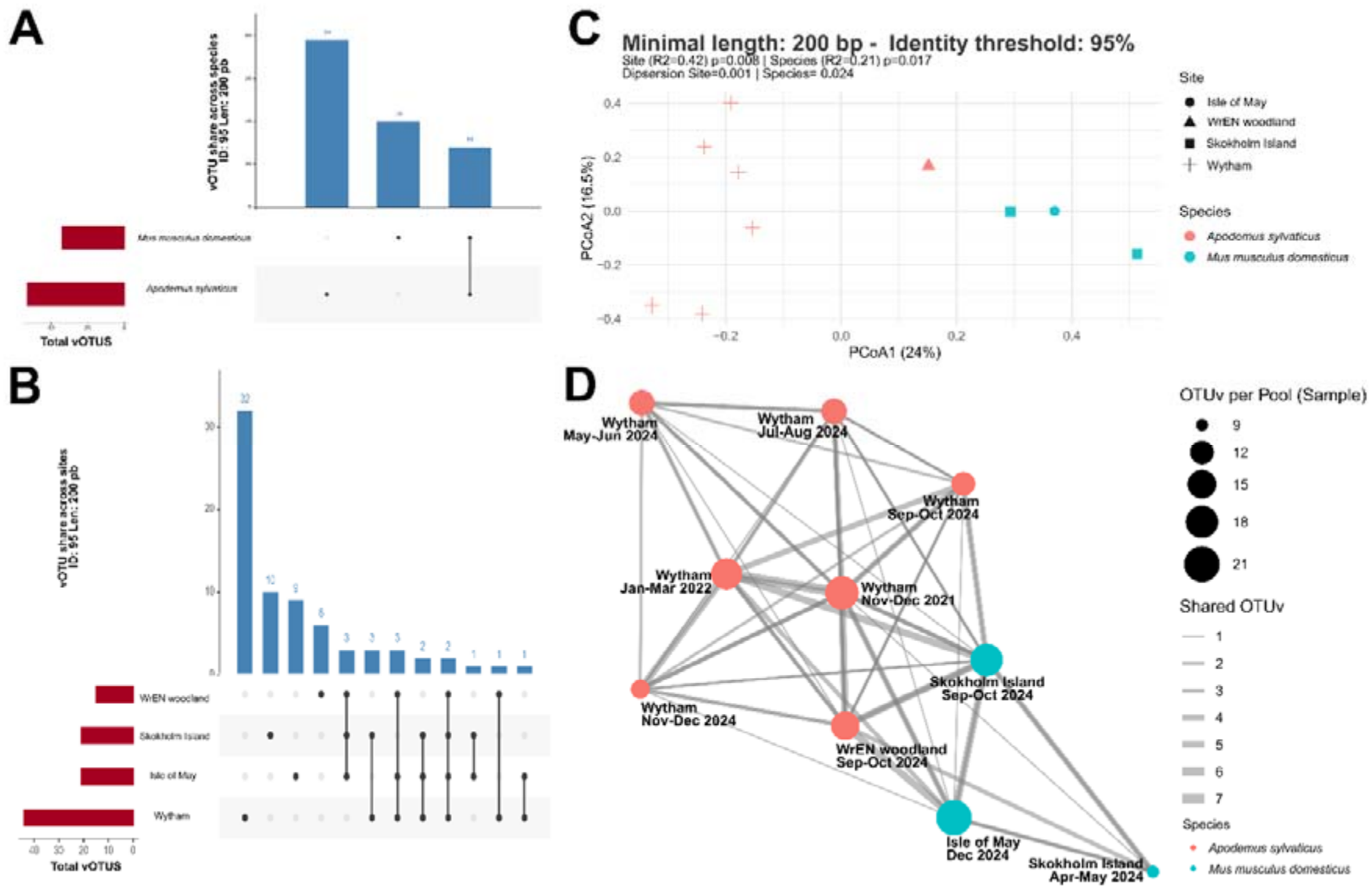
**Vertebrate-associated vOTU diversity across rodent species and sites**. Number of unique vOTUs across host species (A) and sites (B). Principle Coordinate Analysis (PCoA; beta diversity) analysis of pooled samples comparing sites and rodent species (C). Network analysis of shared vOTUs across sites and host species (D).

To account for the number of pools per site/species, another comparison was made using only one pool per location collected at the same time of year. For Sep–Oct (Figure S8B), we identified slightly more vOTUs in Skokholm Island (*M. musculus domesticus*, n = 9). However, Wytham Woods (*A. sylvaticus*) and WrEN sites (*A. sylvaticus*) each had 7 unique vOTUs. Surprisingly, many vOTUs were shared across species/sites (n = 9). We also compared Isle of May (*M. musculus domesticus*) with Wytham Woods (*A. sylvaticus*) during the same sampling period (Nov–Dec, Figure S8C). In this case, the Isle of May (*M. musculus domesticus*) showed a higher number of unique genera (n = 20), and only one vOTU was shared across sites/species.

In the PCoA, considering all sites and timepoints, we identified clear clustering of the vOTU composition by rodent species for PCs 1 and 2 (Figure 3C), with *Mus musculus* clustering separately from *Apodemus sylvaticus*. However, there was no clear distinction in these two axes between the two *Mus musculus* sites (Isle of May and Skokholm Island). In contrast, *A. sylvaticus* showed an apparent separation between the Wytham pools and the pools from WrEN sites in Scotland. However, the overall separation was relatively limited between the WrEN sites pool and the *M. musculus* sites (Skokholm Island and Isle of May). Even though location (p=0.008) and species (p=0.017) were significant predictors of viral community composition based on PERMANOVA, the tests of multivariate dispersion revealed significant heterogeneity among locations (p=0.001), and among species (p=0.025). These results suggest great within grouping variability for both factors that may have contributed to the observed PERMANOVA. Nevertheless, the interpretation of this statistical analysis might be influenced by the number of pools included in the analysis and the confounding effect of rodent species across sites. When we applied different identity and length thresholds (Figure S9), most of the species clustering patterns were maintained. However, under the strictest combination of length and identity thresholds, geographic and species clustering patterns were lost, and some samples were excluded entirely due to the reduction in the number of vOTUs (Figure S9).

The network analysis showed that all pooled samples were connected through shared vOTUs. However, pooled samples from the same rodent species shared more vOTUs (n=59) than pooled samples from different rodent species (n=14) (Figure 3D). This trend was also consistent across the threshold analyses: increasing either the identity or the length threshold strengthened the separation between species. However, it is important to note that the highest thresholds also led to a reduction in the number of pooled samples included, which may influence the robustness of these patterns (FigureS10).

### 3.4 Quantifying the temporal dynamics of Skokholm Island and Wytham Woods at the genus level and vOTU level

At Wytham Woods, the majority of viral genera (all - n=39 and vertebrate-associated - n=7) were detected at only one time point (Figure 4A, top panel). However, the second largest category comprised genera shared across all time points (all n=18, vertebrate associated n=6), indicating a potential “core” set consisting of vertebrate-associated and total viral genera. For the two time points sampled for Skokholm Island (Figure 4A, bottom panel), viral genera composition for all viruses showed a similar pattern to Wytham, with a larger number of genera exclusive to one time point (n=42) and a slightly smaller but still a substantial number (n=28) shared between time points. However, for vertebrate-associated genera, there was a comparatively higher frequency of genera shared across the time points (n=10), than unique to one time point (n=3).

**Figure 4.**
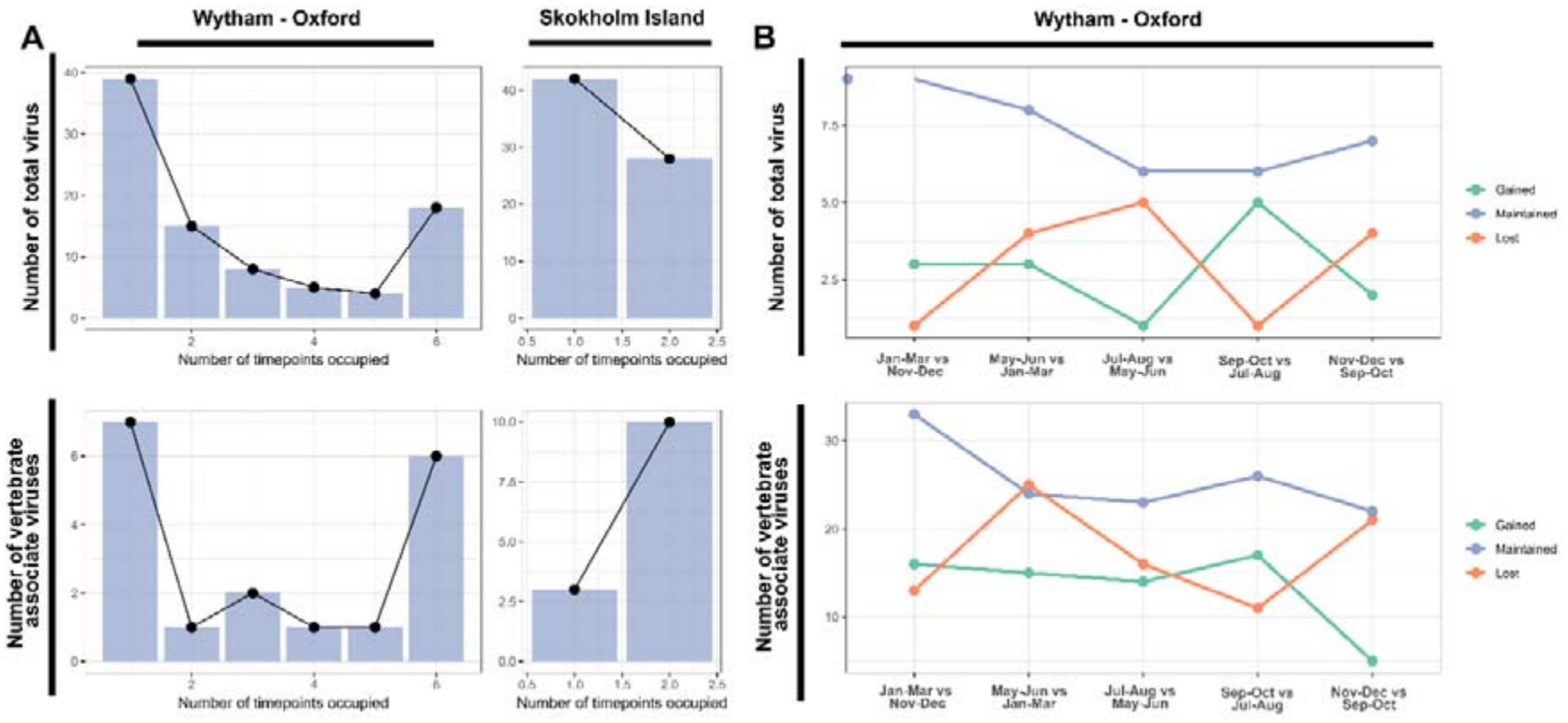
Temporal changes of the virus genera from the Wytham Woods and Skokholm Island pools. Number of total and vertebrate-associated viral genera classified by their temporal occupancy, defined as the number of timepoints in which each genus was detected (A). Number of genera gained, lost, and maintained when comparing each timepoint with the immediately preceding timepoint in Wytham Woods (B).

In terms of temporal dynamics (Figure 4B), we identified a greater number of total viral genera and vertebrate-associated viral genera maintained through time, rather than being lost or gained. Notably, viral genera showed greater loss than gain during the transitions between spring (January to May) and winter (September to November), while a pattern of higher gain than loss of genera was observed during autumn (July to September).

The PCoA of vertebrate associated vOTUs within Wytham pools revealed no clear temporal clustering (Figure 5A); however, a slight separation suggested the presence of two potential clusters. The hierarchical clustering (Figure 5B) of the 95% identity and length 200 bp dataset showed possible clustering of winter/autumn pools (Sep–Oct 2024, Nov–Dec 2021, Nov–Dec 2022, and Jan–Mar 2022) that were distinct from the spring/summer pools (Jul– Aug 2024 and May–Jun 2024). However, not all the dendrograms across the test thresholds (Figure S11) replicated this pattern; this was only observed in three instances, all at the 200bp length threshold with identity thresholds of 90% or above. No clear clustering was observed for longer contigs (500–1,000 bp), as the number of vOTUs decreased substantially.

**Figure 5.**
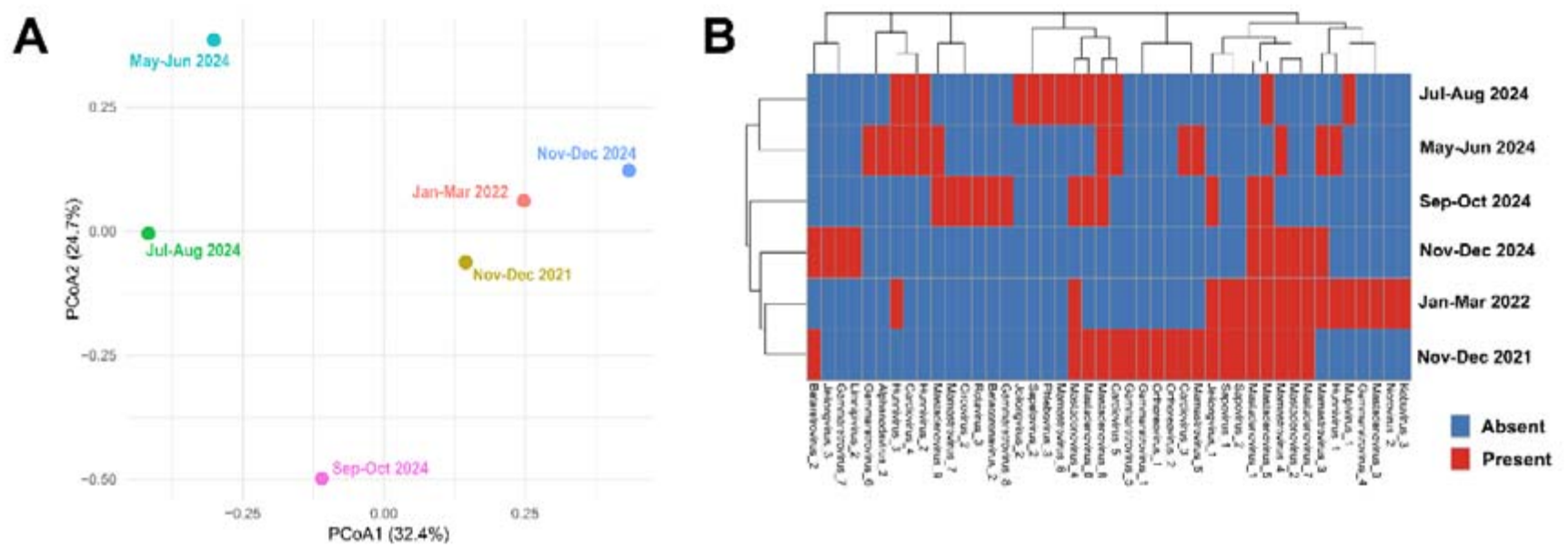
Temporal clustering based on vertebrate associated vOTUs of the Wytham pools. Principle Coordinate Analysis (PCoA; beta diversity) analysed for Wytham pools (A). Hierarchical clustering of Wytham pools based on vOTUs presence/absence matrix (B).

### 3.5 Phylogenetic analysis of Cardiovirus, Sapelovirus and Betacoronavirus

Four genetically divergent *Cardiovirus* contigs were detected across Wytham Woods (N=2 contigs, A24 and MJ24), the Isle of May (n=1 contig, IOM), and Skokholm Island (N=1 contig, SPR22). The Wytham A24 contig in the RdRp gene phylogeny (Figure 6A) clustered most closely with a previously detected Cardiovirus from Wytham Woods in 2017. This clustering pattern was retained in VP1 gene phylogeny, which is based on a longer gene region compared to RdRp gene phylogeny (∼1044 aa, Figure S12A). Notably, the Wytham A24 contig shared 96.2% nucleotide identity with the 2017 Wytham cardiovirus (coverage: 86%). In contrast, Wytham MJ24 contig clustered with *Cardiovirus* E1 sequences, sharing 70.9% nucleotide identity but only 22% coverage against the 2017 Wytham Cardiovirus. Furthermore, these two contigs were detected at different timepoints in Wytham Woods (Figure 6B): A24 was present in the Nov-Dec 2021 and Jul-Aug 2024 pools, with the latter representing peak viral abundance; while MJ24 was present only in the May-Jun 2024 pool. *Cardiovirus* contigs from Isle of May and Skokholm Island clustered closely with *Cardiovirus* B and Theiler’s encephalomyelitis virus sequences (Figure 6A, S12A), which were associated with other rodent species and one wild boar. Interestingly, these two Cardiovirus contigs were each detected exclusively at their respective sites and were never detected together at the same location (Figure 6B).

**Figure 6.**
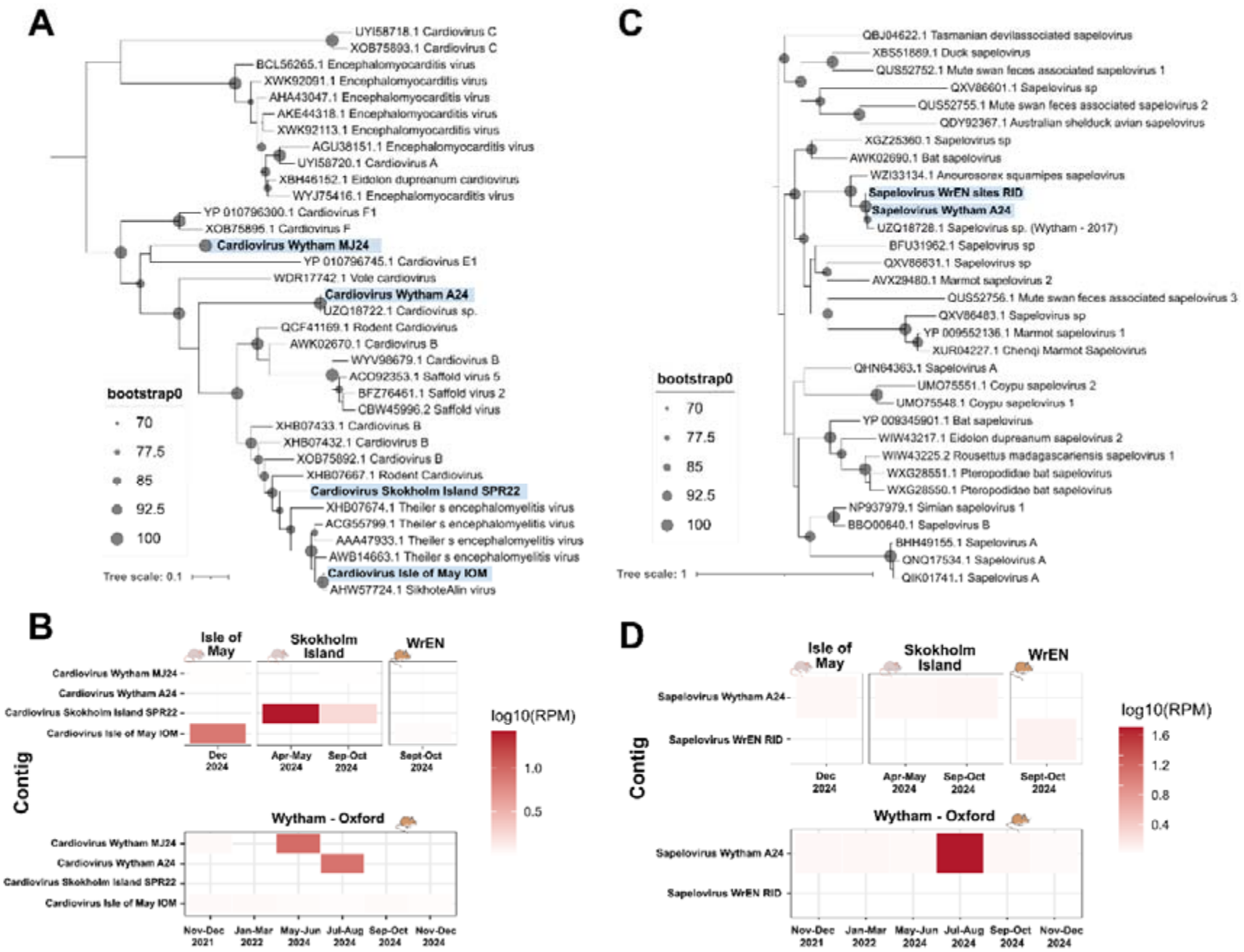
Phylogenetic trees and read abundance for *Cardiovirus* and *Sapelovirus*. Trees were constructed using the neighbour-joining method with 1,000 bootstrap replicates based on amino acid sequences. (A): *Cardiovirus* phylogeny constructed using the RdRp gene (∼456 aa); (B) the relative abundance of the *Cardiovirus* contigs in each pool; (C) *Sapelovirus* phylogeny constructed using the RdRp gene (∼448 aa); and (D) relative abundance of the *Sapelovirus* contigs in each pool.

We detected two unique *Sapelovirus* contigs across two pools (WrEN and Wytham - A24), corresponding to the RdRp gene (∼448 aa). Similar to Wytham Cardioviruses, both Sapelovirus contigs shared a high sequence similarity with a *Sapelovirus* detected in 2017 in Wytham Woods, with 79.4-81.7% nucleotide identity. Strikingly, WrEN Sapelovirus was detected exclusively at the WrEN sites, while the Wytham A24 Sapelovirus was present across all pools (Wytham, Skokholm Island and Isle of May, Figure 6D). The latter was also detected at all timepoints at Wytham, with peak abundance in Jul-Aug 2024. Finally, a *Betacoronavirus* contig (Figure S12B), corresponding to the ORF1ab gene, was detected in the Isle of May pool (IOM). This contig clustered with Murine hepatitis virus and Betacoronavirus 1 sequences, both associated with rodent hosts. Notably, this contig was detected only at this site but at high abundance, accounting for 47% of vertebrate-associated viruses.

## 4. Discussion

We characterised the faecal virome of two wild rodent species, *A. sylvaticus* and *M. musculus domesticus*, across multiple sites and time periods. We identified 15 vertebrate-associated virus families in this study, with most pools dominated by one to three families. Despite observing some viral sharing between sites and rodent species, our results suggest that local ecological factors varying across sites, host species, and time are important determinants of virome composition in wild rodents. In Wytham Woods, where pooled samples spanned multiple seasons, we found evidence of a temporally stable component of the virome maintained throughout the year and a seasonally variable component, with turnover in virus genera between spring–summer and autumn–winter periods. Strikingly, our results also (Phan *et al*. 2011, Kane *et al*. 2024) indicate that two viruses, *Sapelovirus* and *Cardiovirus* (family *Picornaviridae*), have persisted in the Wytham Woods rodent population since 2017. Together, these findings support previous research demonstrating diverse virus communities circulating in wild rodents (Phan *et al*. 2011, Kane *et al*. 2024) and highlight host species, geographic location, and sampling period as key factors in shaping the wild rodent faecal virome UK.

Our study confirms that wild rodents harbour highly diverse and dynamic viral communities (Phan *et al*. 2011, Williams *et al*. 2018, Wu *et al*. 2018, Kane *et al*. 2024). The most abundant families were ssRNA viruses (*Astroviridae*, *Nodaviridae*, *Caliciviridae*, *Phenuiviridae*, *Retroviridae*, *Picornaviridae*, *Coronaviridae),* and two ssDNA viruses (*Adenoviridae*, *Parvoviridae*), consistent with their widespread detection across a broad rodent species and tissues (Phan *et al*. 2011, Smith *et al*. 2012, Du *et al*. 2016, Joshi *et al*. 2016, Williams *et al*. 2018, Zhang C *et al*. 2018, Kumakamba *et al*. 2020, Ch’ng *et al*. 2023, Fisher *et al*. 2023, Raghwani *et al*. 2023). Notably, viral abundance variation across sites and rodent species was predominantly driven by three families: *Coronaviridae*, *Astroviridae* and *Picornaviridae* families, with differences attributable to the following viral genera: *Hunnivirus*, *Kobuvirus*, *Mupivirus*, and *Sapelovirus* (*Picornaviridae*); *Betacoronavirus* (C*oronaviridae*); and *Mamastrovirus* (*Astroviridae*). This suggests that community-level patterns of viral abundance may be shaped by the dynamics of a relatively small number of highly abundant viral genera. Given that *Picornaviridae* and *Coronaviridae* include viruses that affect human and animal health, understanding the factors underlying variation in their abundance is of particular relevance for One Health surveillance.

The patterns of viral community structure differed depending on the metric used, suggesting that taxonomic resolution captures different aspects of virome ecology. This has been suggested in previous studies (Sun *et al*. 2022). At the genus-level, beta diversity based on relative abundance was significantly associated with rodent species, with *M. musculus* pools from Skokholm Island and Isle of May appearing distinct, while *A. sylvaticus* pools from Wytham Woods and WrEN sites clustered together. At the vOTU level, however, neither rodent species or site were significantly associated with beta diversity, and clustering patterns differed - *M. musculus* pools clustered together, while *A. sylvaticus* pools from Wytham Woods and WrEN sites did not. These contrasting patterns likely reflect the different ecological signals captured at each level: genus-level abundance may indicate broader, shared host-virus relationships, whereas vOTUs resolve finer-scale variation in specific lineages that may be more site- or population-specific. However, these interpretations should be considered alongside several important limitations, including: 1) vOTU clustering thresholds that may combine closely related viruses within a pool, potentially underestimating the true diversity, and 2) limited statistical power due to the small number of pools per species and site, particularly for *M. musculus*, and the confounding of host species and sites.

Temporal variation was a key driver of virome composition, with patterns consistent with endemic circulation of core viruses alongside seasonal turnover of individual lineages. A substantial number of viral genera were detected consistently across timepoints, which may reflect persistent infection at the individual level or stable endemic transmission within the rodent population. In contrast, at the vOTU level, community composition showed marked turnover between the spring-summer and autumn-winter seasons, suggesting that while some viruses persist, specific viral lineages fluctuate seasonally. Seasonality has been identified as a key determinant of rodent virome dynamics in previous work in Wytham Woods, with temperature and host density specifically linked to picornavirus diversity and transmission (Raghwani *et al*. 2023). Our findings extend this observation beyond a single viral family to other vertebrate-associated viruses, suggesting that seasonal forcing may be a general feature of rodent virome dynamics, potentially mediated through changes in host immune function, behaviour, demography and the habitat (Altizer *et al*. 2006, Wallace *et al*. 2025). Interestingly, comparing our findings with those of Raghwani et al. (2023) reveals inter-annual shifts in Wytham Woods that extend beyond seasonal variation. While Picornavirus genera *Cardiovirus*, *Hunnivirus* and *Sapelovirus* showed broadly consistent patterns across both studies. In contrast Raghwani et al. (2023) identify *Betacoronavirus* was absent in wood mice and *Mamastrovirus* was detected at only two timepoints; in the current study, both genera were detected consistently throughout the year at relatively high abundance. This observation raises the possibility that virome composition in wild rodent populations can markedly vary between years, potentially reflecting changes in host population structure, environmental conditions, or competitive interactions among co-circulating viruses. To determine which drivers are primarily responsible for inter-annual shifts in wildlife viromes, longer-term longitudinal studies that examine individual-level viromes, rather than pooled samples, will be necessary.

Phylogenetic analyses of three abundant viruses in this study provided further insight into patterns of spatial and temporal structuring of viral lineages. Two genetically distinct cardiovirus lineages were detected in Wytham Woods across two different timepoints. The first clustered with a previously detected cardiovirus from the same site (Raghwani *et al*. 2023), sharing high nucleotide identity and showing similar patterns of abundance across both studies. Although a slight shift in the timing of peak abundance was observed, from June-October in Raghwani et al. (2023) to May-June in the present study. Together, these findings suggest that cardioviruses may persist within the local rodent population over extended periods (2017 to 2024); however, repeated introductions of closely related viruses from surrounding populations cannot be excluded. The second, more divergent cardiovirus was detected at a different timepoint in Wytham wood mice, indicating that genetically distinct cardiovirus lineages may replace or independently invade this population over time. It is possible that the two cardiovirus lineages co-circulate at low levels, but the sequencing depth and pooled samples used in this study may have limited our ability to detect both viruses simultaneously. In contrast, for sapelovirus, the close phylogenetic relationship between contigs from WrEN sites in Scotland and Wytham Woods in England suggests that related lineages can be geographically widespread within the UK. Both viral contigs found in this study clustered with a Sapelovirus detected in Wytham Woods in 2017 - intriguingly, from *A. flavicollis* rather than *A. sylvaticus*. However, the greater sequence divergence between 2017 and 2024 viruses, compared to that observed for Cardiovirus, makes it difficult to determine if *Sapelovirus* is associated with long-term persistence or independent circulation of related viruses.

This study was limited in scale, encompassing only two rodent species and four sites, with a relatively small number of pools per site, which made it challenging to generalize our findings. Although multiple rodent species were sampled at some sites, only the most abundant species was selected for virome sequencing; inclusion of additional sympatric species would have allowed for the effects of host species and site on virome composition to be more clearly separated. Temporal resolution was also limited: pooling samples across 2-3 month windows may obscure fine-scale viral dynamics, and the absence of contemporaneous sampling across all sites restricted our ability to fully separate spatial from temporal effects on virome composition. Two further sources of variation that may affect our findings are differences in sample preservation methods across sites, and the inclusion of more than one rodent species in two pools. Future studies incorporating measurements of abiotic and biotic factors, such as temperature, humidity, host density and movement) would help identify the environmental drivers of seasonal and inter-annual viral turnover in wild rodent populations.

Despite the limitations outlined above, this study provides a foundation for future investigations into the ecological drivers of wildlife viromes. In particular, our findings indicate that viral community dynamics in wild rodents are complex, comprising both stable and temporally variable components, and that some viral lineages can persist within seasonally fluctuating populations. However, disentangling the effects of host, habitat, and seasonality on virome dynamics will require longer-term studies that incorporate systematic sampling across spatiotemporal gradients. Such studies will be critical for understanding the biological and ecological conditions that facilitate viral persistence, spread, and spillover at the wildlife-human interface.

## 5. Acknowledgements

We would like to thank all the volunteers and team members who have contributed to the field work. We thank the NatureScot Isle of May Reserve Managers for their continued support of the fieldwork at their site. Some sites used in this study were part of the WrEN project network (https://www.wren-project.com/). We thank the landowners for access and Elisa Fuentes-Montemayor and Kirsty Park at the University of Stirling for helping with site selection and facilitating access to these sites. Finally, we disclose the use of AI for code improvement and correction, as well for grammar and fluency improvement. All AI generated output was reviewed, revised and approved by the authors.

## 6. Author contributions

Conceptualization: LPT, CF, BM, JR; Funding acquisition: JR, CF; Methodology/Formal Analysis/Visualization: LPT; Resources: JR, AR, EM, ER, SK, CF; Writing - original draft: LPT, BM; CF, JR; Writing - review and editing: KE, IM, LB, SK, AR, EM, ER.

## 6. Data availability statement

Sequences will be submitted and available in SRA (Sequence Read Archive). Contigs for the viruses assembled in this study will be submitted in NCBI.

