## Supplementary_Information for "Spatiotemporal characterization of the faecal virome in wild rodents from the United Kingdom"

**Supplementary Figures**

Figure S10……..……………………………………………………………………………………7

Figure S11……..……………………………………………………………………………………8

Figure S12……..……………………………………………………………………………………8

**Supplementary Tables**

Table S1…………………………………………………………………………………………..…9

Table S2……………………………………………………………………………………………10

Table S3……………………………………………………………………………………………21

Table S4……………………………………………………………………………………………30

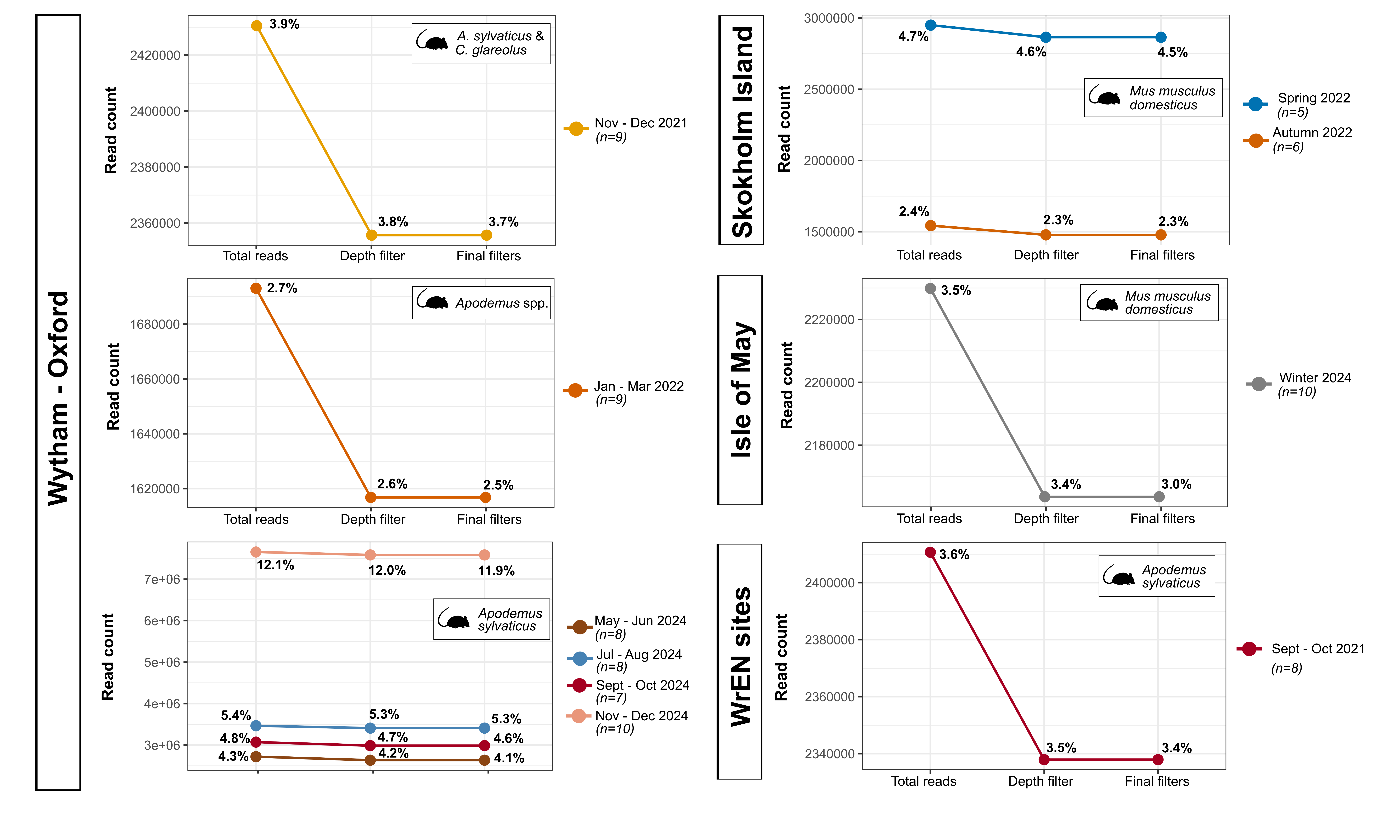

**Figure S1. Read counts across sequential filtering steps.** Read counts for each sample following sequential filtering steps for each pool per location (Wytham Woods, Skokholm Island, Isle of May, and WrEN sites). Total reads correspond to read counts post-Trimmomatic basic quality filtering; Depth filter corresponds to read counts after removing contigs with average depth of 3 and minimum depth <1; Final filter indicates read counts after removing contigs shorter than 200 bp and with a read depth less than 1 read per 10 million. Numbers in the legends indicate the number of individuals per pool).

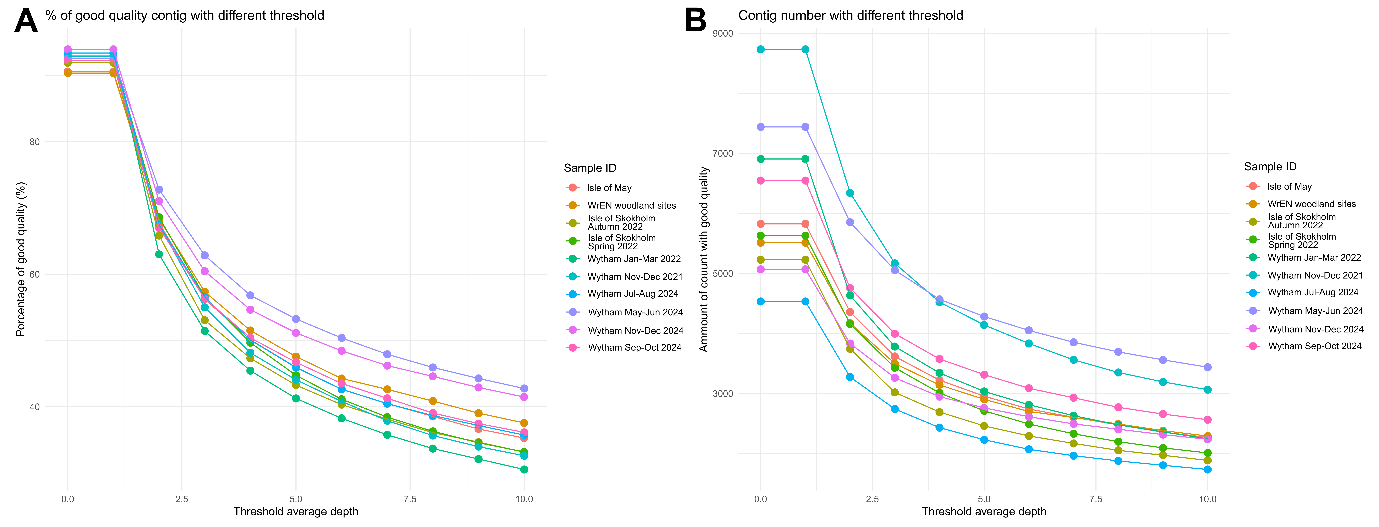

**Figure S2.** **Effect of average depth threshold on contig quality filtering.** Comparison of filtering thresholds for low-quality sequences across an average depth range of 0 to 10**.** Percentage of high-quality contigs retained after filtering (A) and the total number of contigs (B) are shown.

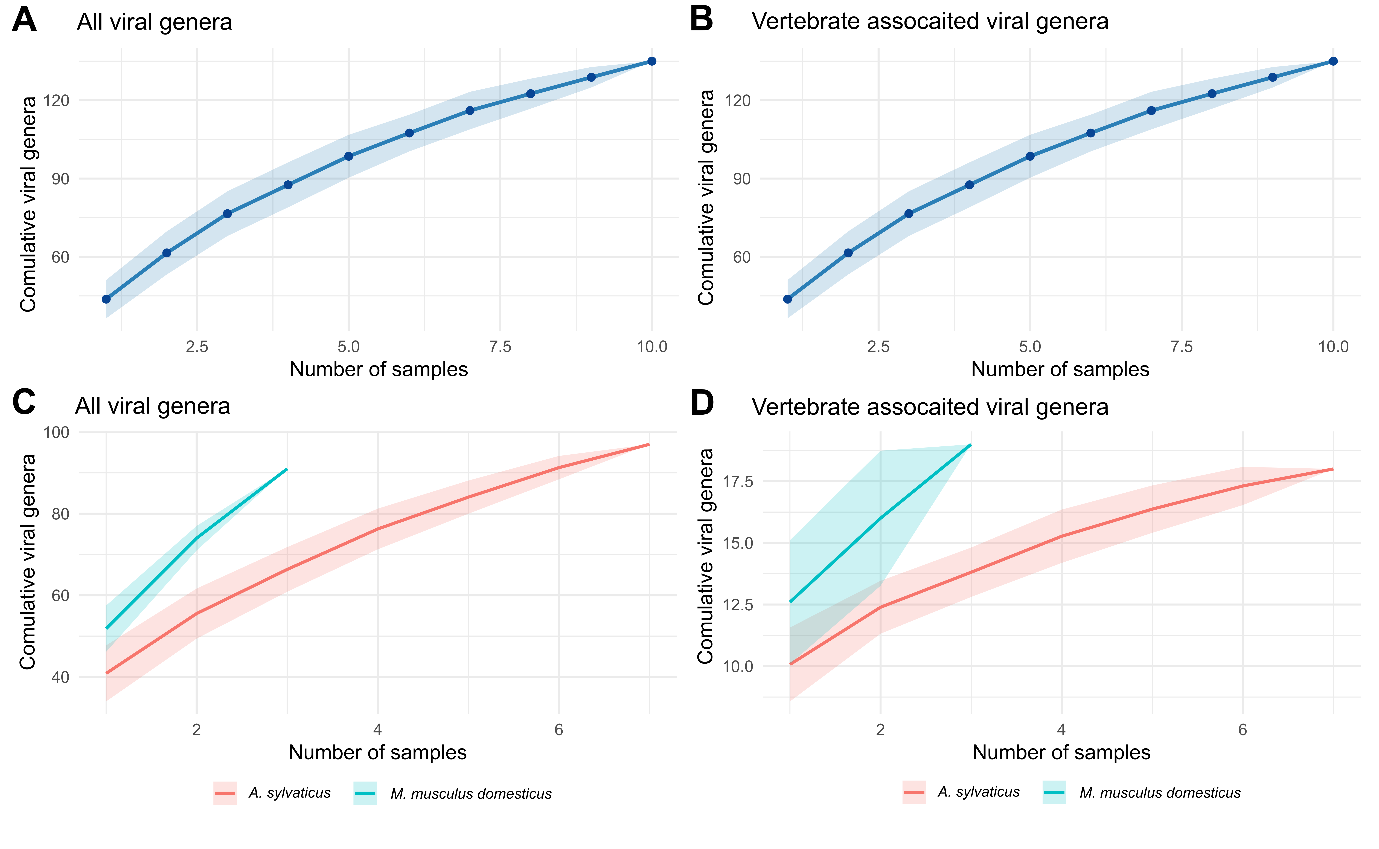

**Figure S3**. **Species accumulation curves.** Species accumulation curves for all viral genera (A), vertebrate-associated viruses (B), all viral genera stratified by rodent species for all viral genera (C), and vertebrate-associated viruses stratified by rodent species (D).

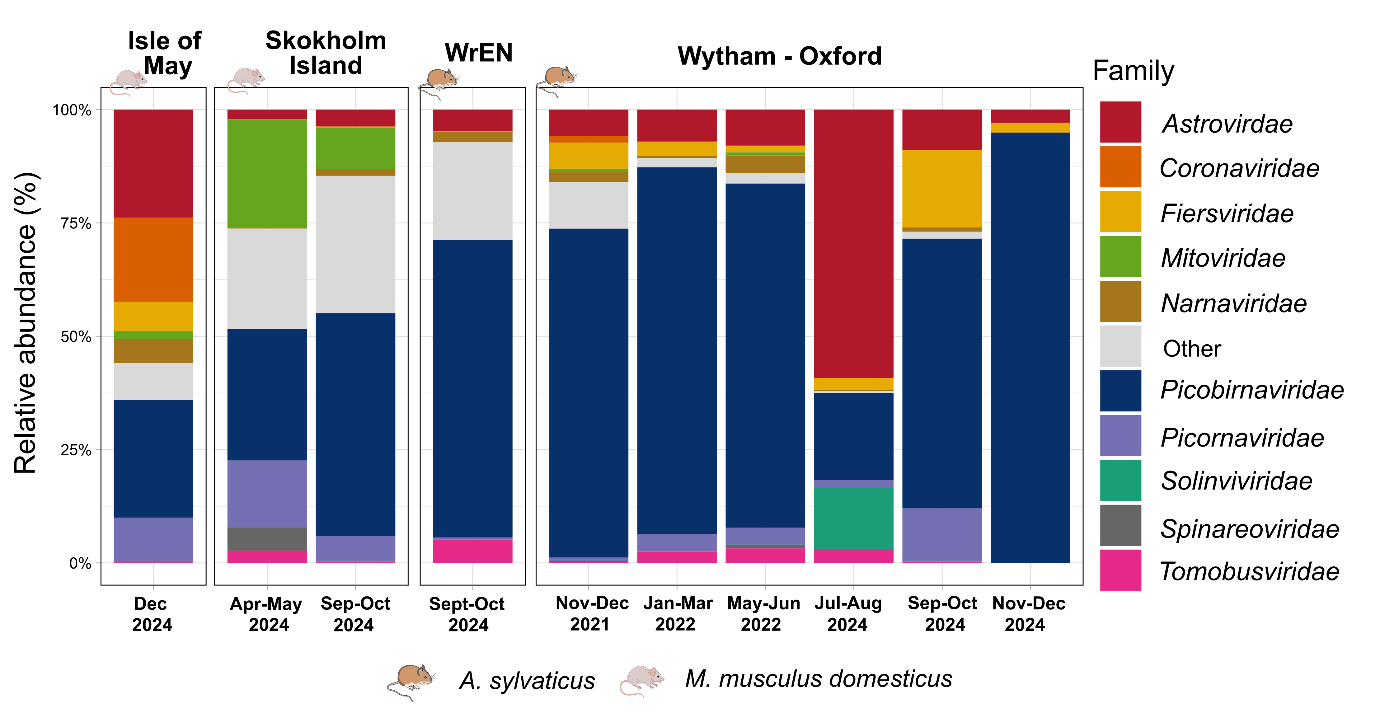

**Figure S4. Comparison of read abundance at the viral family level across sites, timepoints, and rodent species.** Rodent illustrations downloaded from Open Science Art (Kissinger, 2024).

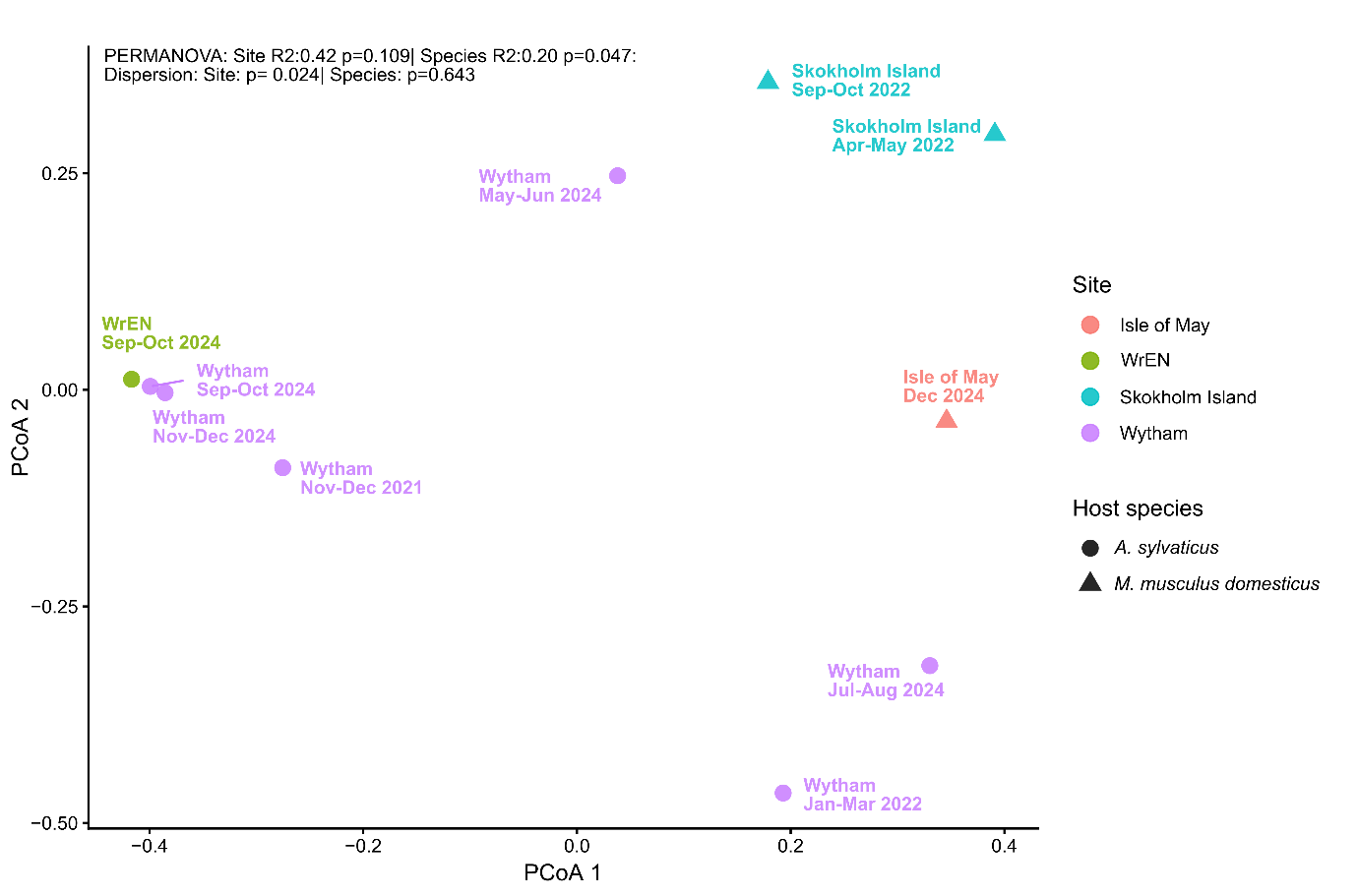

**Figure S5. Principal coordinate analysis (PCoA) of beta diversity across all pools based on Bray-Curtis dissimilarity of read abundance.** Pools are coloured by location and shapes indicate rodent species.

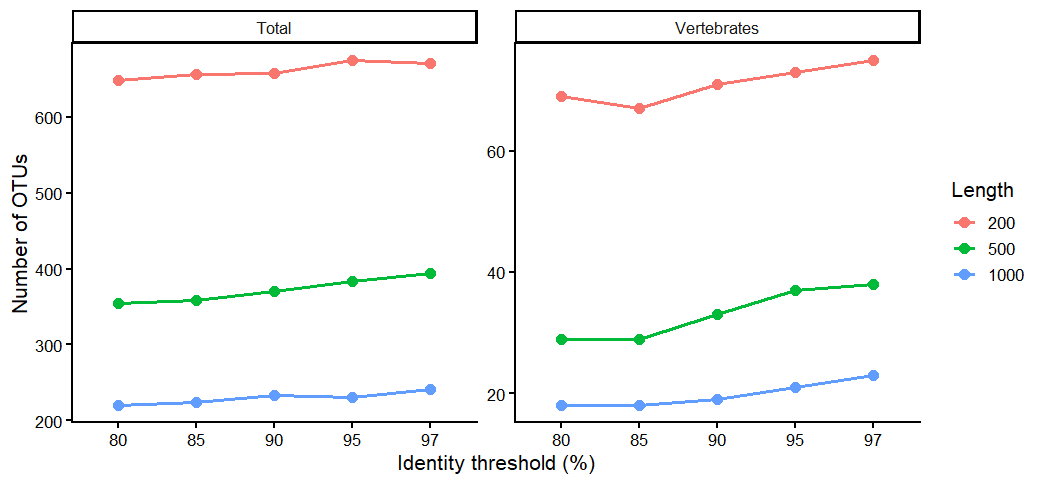

**Figure S6. Number of vOTUs for all pools using sequence identity thresholds ranging from 80% to 97% and different minimum contig lengths (200 bp, 500 bp, and 1000 bp), for total vOTUs and vertebrate-associated vOTUs.**

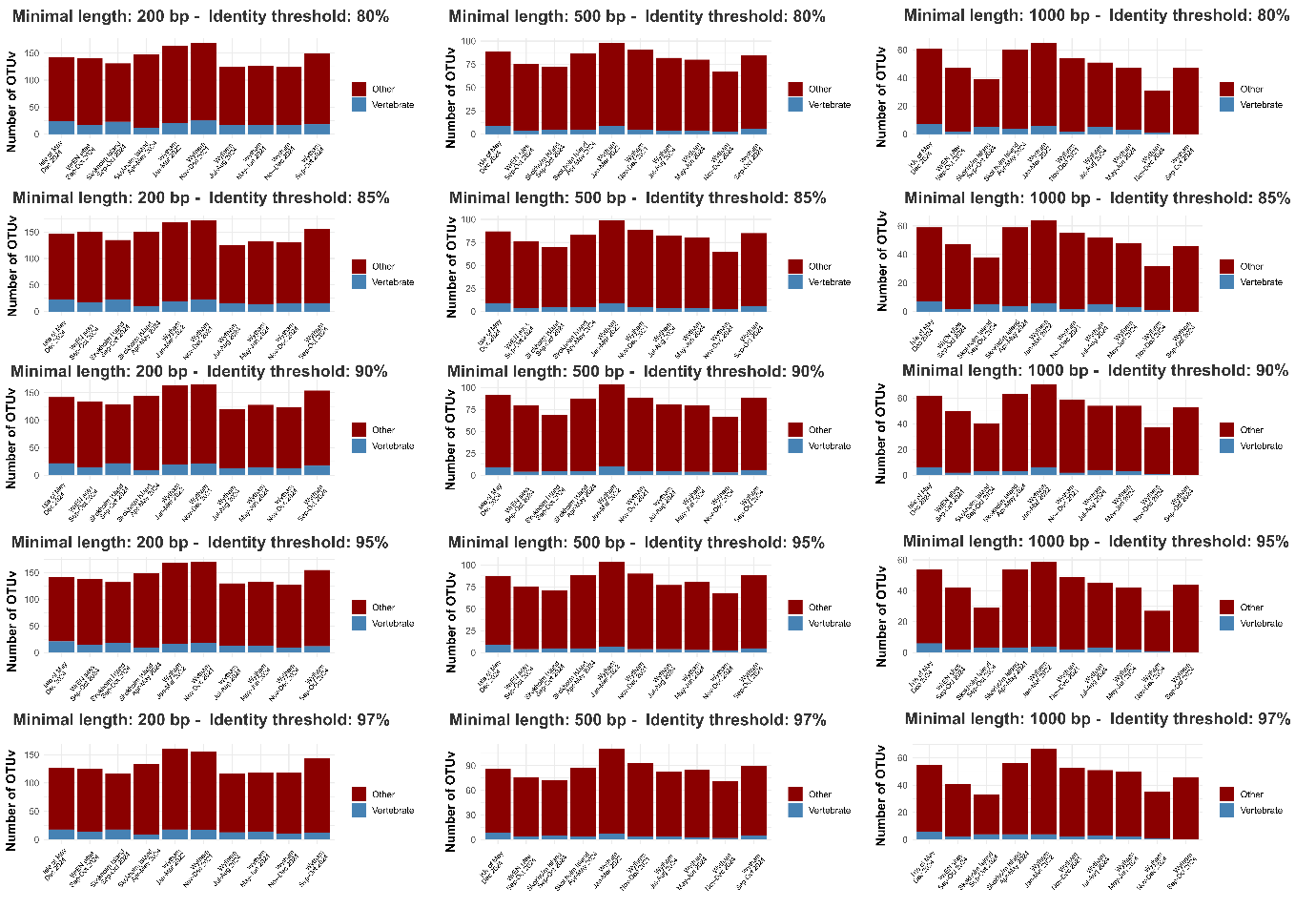

**Figure S7. Number of total vOTUs and vertebrate associated vOTUs for each pooled sample,** using identity thresholds ranging from 80% to 97% and different minimum contig lengths (200 bp, 500 bp, and 1000 bp).

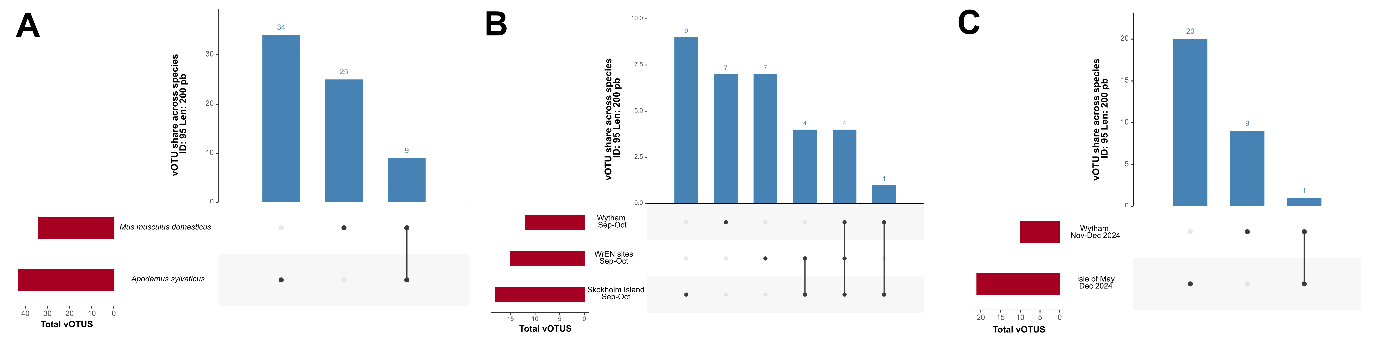

**Figure S8. Number of unique vOTUs across host species excluding pools contain non-A. sylvaticus individuals *(C. glareolus and A. flavicollis)***

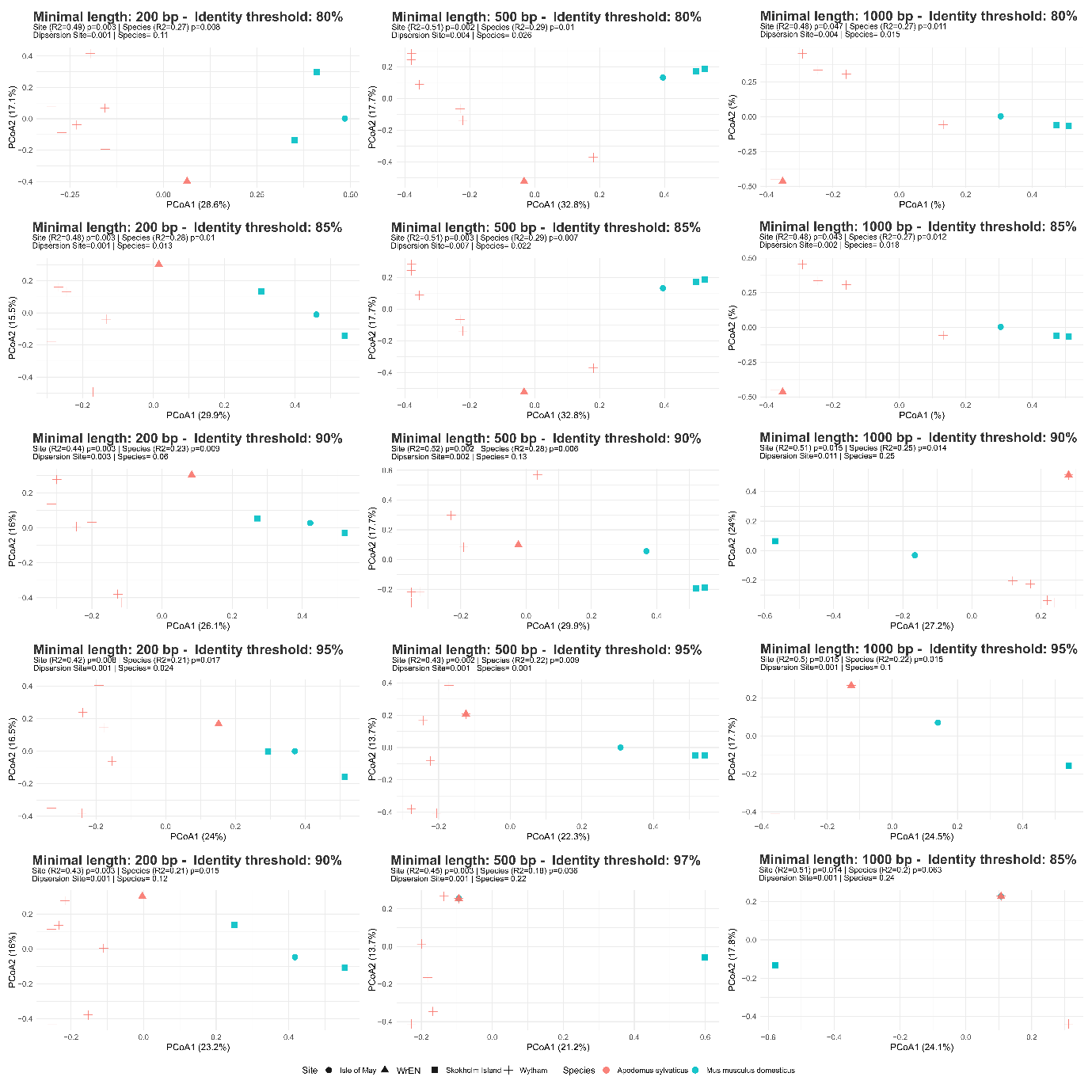

**Figure S9. Principal component analysis (PCoA) of beta diversity across all samples by location (shape) and rodent species (colour)**. PCoA performed separately for OTUs inferred under each combination of sequence identity thresholds (80%-97%) and minimum contig lengths (200 bp, 500 bp, and 1000 bp). PERMANOVA results based on Jaccard dissimilarity are shown for site, rodent species.

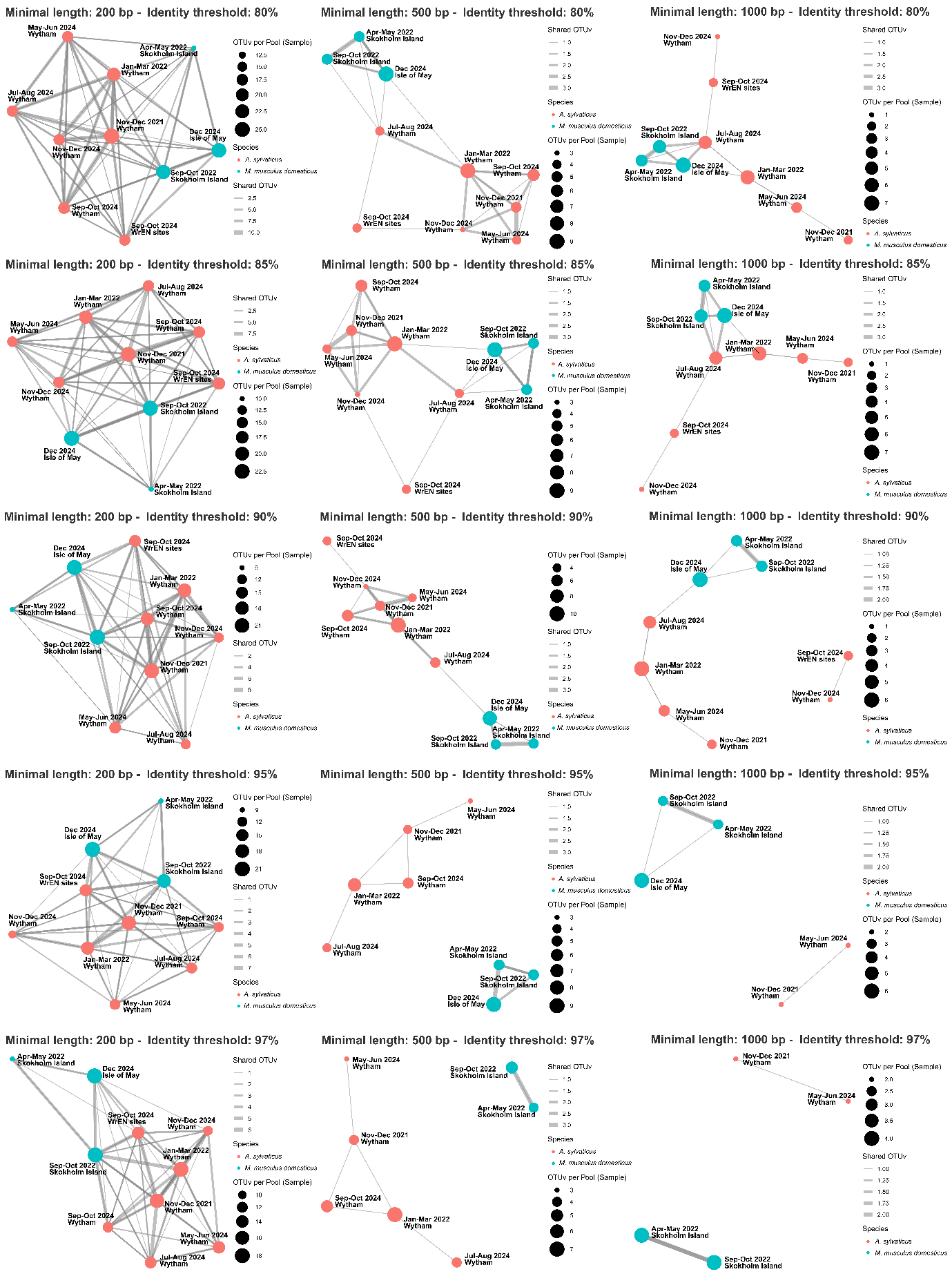

**Figure S10. Network analysis of shared vertebrate-associated vOTUs between samples.** Networks are presented for vOTUs inferred under each combination of sequence identity threshold (80%-97%) and minimum contig lengths (200 bp, 500 bp, and 1000 bp).

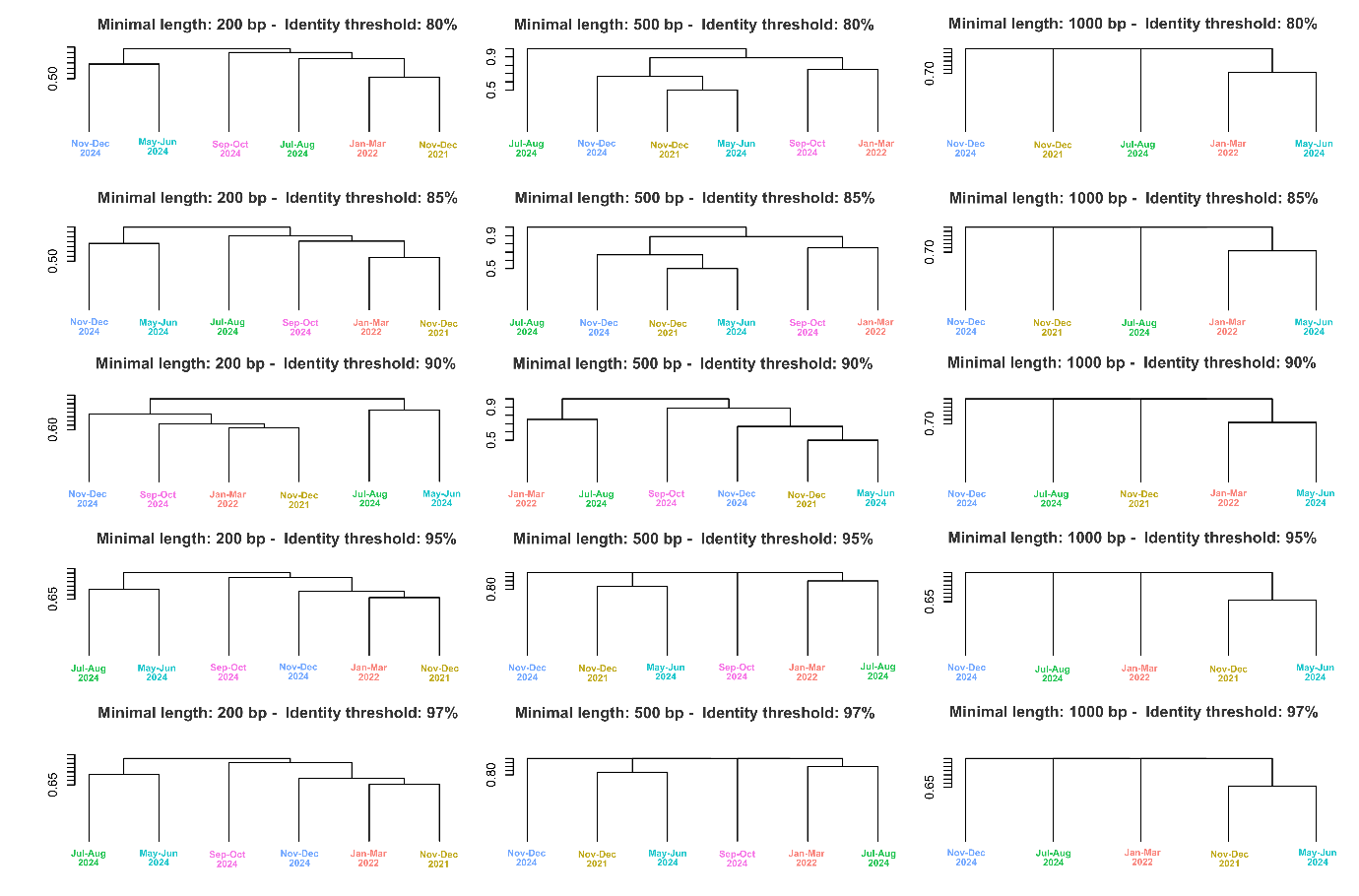

**Figure S11. Dendrogram of hierarchical clustering of Wytham timepoints**. Dendrograms are presented for vOTUs inferred under each combination of sequence identity threshold (80%-97%) and minimum contig length (200 bp, 500 bp, and 1000 bp).

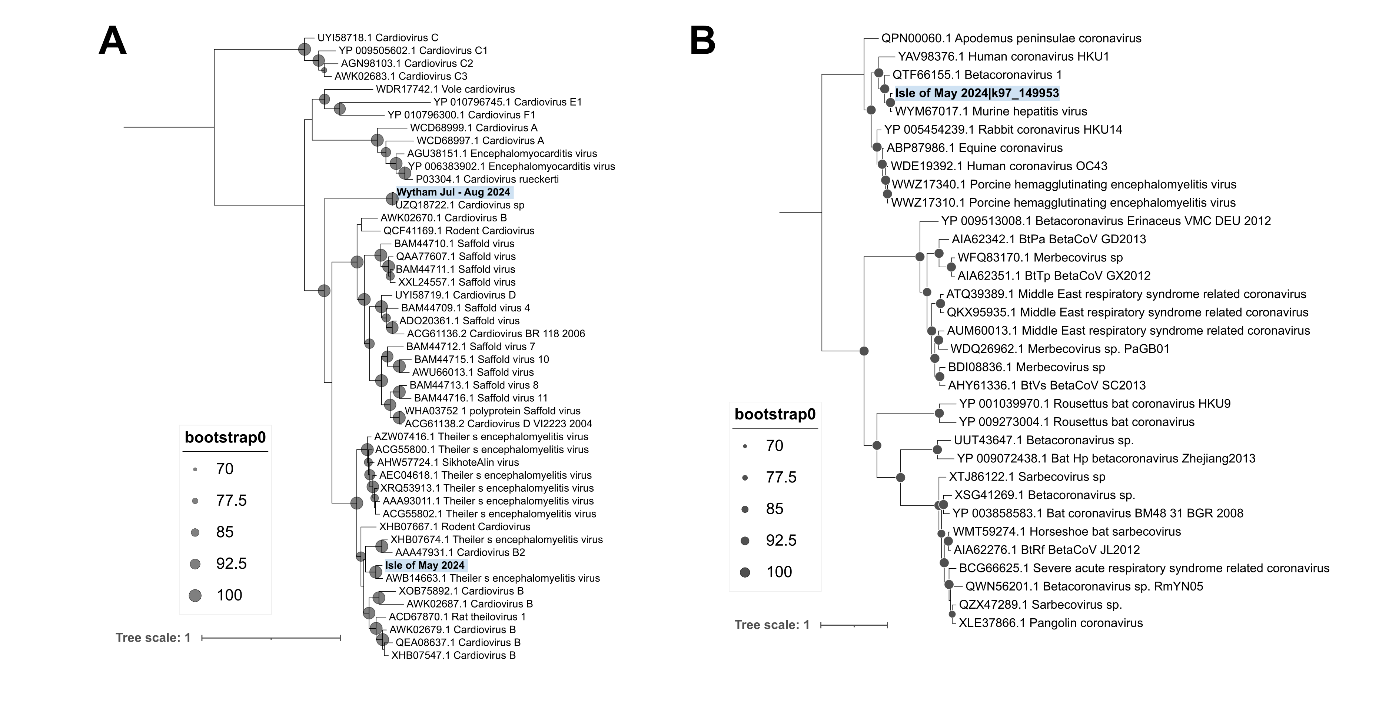

**Figure S12. Phylogenetic trees and read abundance of *Cardiovirus* and *Betacoronavirus*.** Neighbour-joining trees were constructed with 1,000 bootstrap replicates: (A) *Cardiovirus* using the VP1 gene (~1044 aa) and (B) *Betacoronavirus* using the ORF1ab gene (~3557 aa).

**Table S1.** Specific traps, settings, and location, method of preservation

| **Site** | **Traps** | **Habitat setting** | **Approximate location** | **Method of preservation** | **Timepoints** |
| --- | --- | --- | --- | --- | --- |
| WrEN, Scotland | Ugglan 2 | Woodland creation sites (2 woodlands) | 56.0269545, -3.8265606 | Flash frozen on dry ice | Single timepoint - Autumn 2024 (Sep - Oct) |
| Wytham, Oxford, England | Small Sherman traps | Deciduous ancient semi-natural woodland  Coniferous woodland | 51.7689° N, 1.3300° W | Flash frozen on dry ice | Multiple timepoint |
| Skokholm Island, Wales | Small Sherman traps | Two locations on the island - ‘Observatory’ (inland) and ‘Quarry’ (coastal) | 51.6978° N, 5.2774° W | DNA/RNA Shield and/or -20°C/-80°C | Multiple timepoint - Autumn (July-Sep) and Spring (April) |
| Isle of May, Scotland | Longworth traps | Firth of Fourth, Scotland (2 woodlands) | 56°11'11.6"N, 2°33'24.1"W | Flash frozen on dry ice | Single time point - December 2024 |

| **Table S2. Host association of each genera based on ICTV** | | | |
| --- | --- | --- | --- |
| **Family** | **Genus** | **Host_range** | **Genome** |
| Ackermannviridae | Kuttervirus | Bacteria | dsDNA |
| Ackermannviridae | Taipeivirus | Bacteria | dsDNA |
| Ackermannviridae | Tedavirus | Bacteria | dsDNA |
| Adenoviridae | Mastadenovirus | Vertebrate | dsDNA |
| Adintoviridae | Betadintovirus | Vertebrate | dsDNA |
| Aliceevansviridae | Brussowvirus | Bacteria | dsDNA |
| Alphaflexiviridae | Allexivirus | Plants | ss+RNA |
| Alphaflexiviridae | Potexvirus | Plants | ss+RNA |
| Alphatetraviridae | Omegatetravirus | Lepidoptera | ss+RNA |
| Amalgaviridae | Amalgavirus | Plants | dsRNA |
| Anelloviridae | Betatorquevirus | Vertebrate | ssDNA |
| Arenaviridae | Arenavirus | Vertebrate | ss-RNA |
| Arenaviridae | Mammarenavirus | Vertebrate | ss-RNA |
| Artoviridae | Peropuvirus | Arthropods | ss-RNA |
| Astroviridae | Mamastrovirus | Vertebrate | ss+RNA |
| Autographiviridae | Acadevirus | Bacteria | dsDNA |
| Autographiviridae | Aerosvirus | Bacteria | dsDNA |
| Autographiviridae | Aghbyvirus | Bacteria | dsDNA |
| Autographiviridae | Ahphunavirus | Bacteria | dsDNA |
| Autographiviridae | Apdecimavirus | Bacteria | dsDNA |
| Autographiviridae | Berlinvirus | Bacteria | dsDNA |
| Autographiviridae | Chatterjeevirus | Bacteria | dsDNA |
| Autographiviridae | Chosvirus | Bacteria | dsDNA |
| Autographiviridae | Cronosvirus | Bacteria | dsDNA |
| Autographiviridae | Drulisvirus | Bacteria | dsDNA |
| Autographiviridae | Eapunavirus | Bacteria | dsDNA |
| Autographiviridae | Elunavirus | Bacteria | dsDNA |
| Autographiviridae | Eracentumvirus | Bacteria | dsDNA |
| Autographiviridae | Friunavirus | Bacteria | dsDNA |
| Autographiviridae | Ghunavirus | Bacteria | dsDNA |
| Autographiviridae | Gutovirus | Bacteria | dsDNA |
| Autographiviridae | Gyeongsanvirus | Bacteria | dsDNA |
| Autographiviridae | Helsettvirus | Bacteria | dsDNA |
| Autographiviridae | Jarilovirus | Bacteria | dsDNA |
| Autographiviridae | Kakivirus | Bacteria | dsDNA |
| Autographiviridae | Kayfunavirus | Bacteria | dsDNA |
| Autographiviridae | Kelmasvirus | Bacteria | dsDNA |
| Autographiviridae | Kotilavirus | Bacteria | dsDNA |
| Autographiviridae | Koutsourovirus | Bacteria | dsDNA |
| Autographiviridae | Maculvirus | Bacteria | dsDNA |
| Autographiviridae | Minipunavirus | Bacteria | dsDNA |
| Autographiviridae | Murciavirus | Bacteria | dsDNA |
| Autographiviridae | Ningirsuvirus | Bacteria | dsDNA |
| Autographiviridae | Pairvirus | Bacteria | dsDNA |
| Autographiviridae | Panjvirus | Bacteria | dsDNA |
| Autographiviridae | Pektosvirus | Bacteria | dsDNA |
| Autographiviridae | Percyvirus | Bacteria | dsDNA |
| Autographiviridae | Pelagivirus | Bacteria | dsDNA |
| Autographiviridae | Phimunavirus | Bacteria | dsDNA |
| Autographiviridae | Phutvirus | Bacteria | dsDNA |
| Autographiviridae | Piedvirus | Bacteria | dsDNA |
| Autographiviridae | Pienvirus | Bacteria | dsDNA |
| Autographiviridae | Przondovirus | Bacteria | dsDNA |
| Autographiviridae | Qadamvirus | Bacteria | dsDNA |
| Autographiviridae | Sednavirus | Bacteria | dsDNA |
| Autographiviridae | Serkorvirus | Bacteria | dsDNA |
| Autographiviridae | Stompelvirus | Bacteria | dsDNA |
| Autographiviridae | Stompvirus | Bacteria | dsDNA |
| Autographiviridae | Sukuvirus | Bacteria | dsDNA |
| Autographiviridae | Teetrevirus | Bacteria | dsDNA |
| Autographiviridae | Teseptimavirus | Bacteria | dsDNA |
| Autographiviridae | Troedvirus | Bacteria | dsDNA |
| Autographiviridae | Trungvirus | Bacteria | dsDNA |
| Autographiviridae | Tuodvirus | Bacteria | dsDNA |
| Autographiviridae | Uliginvirus | Bacteria | dsDNA |
| Autographiviridae | Unyawovirus | Bacteria | dsDNA |
| Autographiviridae | Vectrevirus | Bacteria | dsDNA |
| Autographiviridae | Zindervirus | Bacteria | dsDNA |
| Baculoviridae | Alphabaculovirus | Arthropods | dsDNA |
| Baculoviridae | Betabaculovirus | Arthropods | dsDNA |
| Betaflexiviridae | Carlavirus | Plants | ss+RNA |
| Betaflexiviridae | Foveavirus | Plants | ss+RNA |
| Betaflexiviridae | Trichovirus | Plants | ss+RNA |
| Betaflexiviridae | Vitivirus | Plants | ss+RNA |
| Bidnaviridae | Bidensovirus | Invertebrates | ssDNA |
| Blumeviridae | Dehkhevirus | Prokaryotes | ss+RNA |
| Blumeviridae | Kahraivirus | Prokaryotes | ss+RNA |
| Blumeviridae | Kemiovirus | Prokaryotes | ss+RNA |
| Blumeviridae | Konmavirus | Prokaryotes | ss+RNA |
| Blumeviridae | Marskhivirus | Prokaryotes | ss+RNA |
| Blumeviridae | Tinebovirus | Prokaryotes | ss+RNA |
| Blumeviridae | Wahdswovirus | Prokaryotes | ss+RNA |
| Blumeviridae | Yenihzavirus | Prokaryotes | ss+RNA |
| Bornaviridae | Orthobornavirus | Vertebrate | ss-RNA |
| Botourmiaviridae | Ourmiavirus | Plants | ss+RNA |
| Caliciviridae | Minovirus | Vertebrate | ss+RNA |
| Caliciviridae | Norovirus | Vertebrate | ss+RNA |
| Caliciviridae | Sapovirus | Vertebrate | ss+RNA |
| Carmotetraviridae | Alphacarmotetravirus | Lepidoptera | ss+RNA |
| Casjensviridae | Enchivirus | Bacteria | dsDNA |
| Casjensviridae | Gediminasvirus | Bacteria | dsDNA |
| Casjensviridae | Redjacvirus | Bacteria | dsDNA |
| Casjensviridae | Sharonstreetvirus | Bacteria | dsDNA |
| Casjensviridae | Zhonglingvirus | Bacteria | dsDNA |
| Caulimoviridae | Cavemovirus | Plants | dsDNA |
| Caulimoviridae | Solendovirus | Plants | dsDNA |
| Chaseviridae | Myducvirus | Bacteria | dsDNA |
| Chaseviridae | Pahsextavirus | Bacteria | dsDNA |
| Chaseviridae | Sabourvirus | Bacteria | dsDNA |
| Chuviridae | Morsusvirus | Invertebrates | ss-RNA |
| Chuviridae | Scarabeuvirus | Invertebrates | ss-RNA |
| Circoviridae | Circovirus | Vertebrate | ssDNA |
| Circoviridae | Cyclovirus | Vertebrate | ssDNA |
| Closteroviridae | Crinivirus | Plants | ss+RNA |
| Coronaviridae | Alphacoronavirus | Vertebrate | ss+RNA |
| Coronaviridae | Betacoronavirus | Vertebrate | ss+RNA |
| Crevaviridae | Junduvirus | Bacteria | dsDNA |
| Cruliviridae | Lincruvirus | Crustacea | ss-RNA |
| Deltaflexiviridae | Deltaflexivirus | Plants | ss+RNA |
| Demerecviridae | Epseptimavirus | Bacteria | dsDNA |
| Demerecviridae | Myunavirus | Bacteria | dsDNA |
| Demerecviridae | Shenzhenvirus | Bacteria | dsDNA |
| Demerecviridae | Sugarlandvirus | Bacteria | dsDNA |
| Demerecviridae | Tequintavirus | Bacteria | dsDNA |
| Demerecviridae | Thalassavirus | Bacteria | dsDNA |
| Dicistroviridae | Aparavirus | Invertebrates | ss+RNA |
| Dicistroviridae | Cripavirus | Invertebrates | ss+RNA |
| Dicistroviridae | Triatovirus | Invertebrates | ss+RNA |
| Drexlerviridae | Changchunvirus | Bacteria | dsDNA |
| Drexlerviridae | Eclunavirus | Bacteria | dsDNA |
| Drexlerviridae | Hanrivervirus | Bacteria | dsDNA |
| Drexlerviridae | Henuseptimavirus | Bacteria | dsDNA |
| Drexlerviridae | Hicfunavirus | Bacteria | dsDNA |
| Drexlerviridae | Jhansiroadvirus | Bacteria | dsDNA |
| Drexlerviridae | Kyungwonvirus | Bacteria | dsDNA |
| Drexlerviridae | Loudonvirus | Bacteria | dsDNA |
| Drexlerviridae | Nouzillyvirus | Bacteria | dsDNA |
| Drexlerviridae | Sertoctavirus | Bacteria | dsDNA |
| Drexlerviridae | Tlsvirus | Bacteria | dsDNA |
| Drexlerviridae | Vilniusvirus | Bacteria | dsDNA |
| Drexlerviridae | Warwickvirus | Bacteria | dsDNA |
| Drexlerviridae | Webervirus | Bacteria | dsDNA |
| Duinviridae | Beshanovirus | Prokaryotes | ss+RNA |
| Duinviridae | Kahshuvirus | Prokaryotes | ss+RNA |
| Duinviridae | Kohmavirus | Prokaryotes | ss+RNA |
| Duinviridae | Tehuhdavirus | Prokaryotes | ss+RNA |
| Endornaviridae | Alphaendornavirus | Plants; Fungi; Oomycetes | ss+RNA |
| Fiersviridae | Andhasavirus | Bacteria | ss+RNA |
| Fiersviridae | Brudgevirus | Bacteria | ss+RNA |
| Fiersviridae | Emesvirus | Bacteria | ss+RNA |
| Fiersviridae | Hihdivirus | Bacteria | ss+RNA |
| Fiersviridae | Fagihyuvirus | Bacteria | ss+RNA |
| Fiersviridae | Glincaevirus | Bacteria | ss+RNA |
| Fiersviridae | Kemicevirus | Bacteria | ss+RNA |
| Fiersviridae | Kowinovirus | Bacteria | ss+RNA |
| Fiersviridae | Lohmavirus | Bacteria | ss+RNA |
| Fiersviridae | Mihkrovirus | Bacteria | ss+RNA |
| Fiersviridae | Muyegivirus | Bacteria | ss+RNA |
| Fiersviridae | Owenocuvirus | Bacteria | ss+RNA |
| Fiersviridae | Perrunavirus | Bacteria | ss+RNA |
| Fiersviridae | Poncivirus | Bacteria | ss+RNA |
| Fiersviridae | Qubevirus | Bacteria | ss+RNA |
| Fiersviridae | Tohvovirus | Bacteria | ss+RNA |
| Fiersviridae | Wyahnevirus | Bacteria | ss+RNA |
| Fiersviridae | Yuhrihovirus | Bacteria | ss+RNA |
| Flaviviridae | Hepacivirus | Vertebrate | ss+RNA |
| Flaviviridae | Orthoflavivirus | Vertebrate | ss+RNA |
| Flaviviridae | Pestivirus | Vertebrate | ss+RNA |
| Geminiviridae | Begomovirus | Plants | ssDNA |
| Geminiviridae | Mastrevirus | Plants | ssDNA |
| Genomoviridae | Gemycircularvirus | Fungi | ssDNA |
| Genomoviridae | Gemygorvirus | Fungi | ssDNA |
| Genomoviridae | Gemykolovirus | Fungi | ssDNA |
| Grimontviridae | Privateervirus | Bacteria | dsDNA |
| Guelinviridae | Brucesealvirus | Bacteria | dsDNA |
| Guelinviridae | Capvunavirus | Bacteria | dsDNA |
| Guelinviridae | Gregsiragusavirus | Bacteria | dsDNA |
| Guelinviridae | Susfortunavirus | Bacteria | dsDNA |
| Hantaviridae | Orthohantavirus | Vertebrate | ss-RNA |
| Hantaviridae | Thottimvirus | Vertebrate | ss-RNA |
| Hepeviridae | Rocahepevirus | Vertebrate | ss+RNA |
| Herelleviridae | Agatevirus | Bacteria | dsDNA |
| Herelleviridae | Bastillevirus | Bacteria | dsDNA |
| Herelleviridae | Bequatrovirus | Bacteria | dsDNA |
| Herelleviridae | Caeruleovirus | Bacteria | dsDNA |
| Herelleviridae | Eldridgevirus | Bacteria | dsDNA |
| Herelleviridae | Goettingenvirus | Bacteria | dsDNA |
| Herelleviridae | Grisebachstrassevirus | Bacteria | dsDNA |
| Herelleviridae | Hopescreekvirus | Bacteria | dsDNA |
| Herelleviridae | Jeonjuvirus | Bacteria | dsDNA |
| Herelleviridae | Kayvirus | Bacteria | dsDNA |
| Herelleviridae | Klumppvirus | Bacteria | dsDNA |
| Herelleviridae | Kochikohdavirus | Bacteria | dsDNA |
| Herelleviridae | Matervirus | Bacteria | dsDNA |
| Herelleviridae | Nitunavirus | Bacteria | dsDNA |
| Herelleviridae | Okubovirus | Bacteria | dsDNA |
| Herelleviridae | Pecentumvirus | Bacteria | dsDNA |
| Herelleviridae | Schiekvirus | Bacteria | dsDNA |
| Herelleviridae | Sepunavirus | Bacteria | dsDNA |
| Herelleviridae | Shalavirus | Bacteria | dsDNA |
| Herelleviridae | Silviavirus | Bacteria | dsDNA |
| Herelleviridae | Siophivirus | Bacteria | dsDNA |
| Herelleviridae | Tsarbombavirus | Bacteria | dsDNA |
| Herelleviridae | Tybeckvirus | Bacteria | dsDNA |
| Herelleviridae | Watanabevirus | Bacteria | dsDNA |
| Hypoviridae | Betahypovirus | Fungi | dsRNA |
| Hypoviridae | Hypovirus | Fungi | dsRNA |
| Hypoviridae | Thetahypovirus | Fungi | dsRNA |
| Iflaviridae | Iflavirus | Insect | ss+RNA |
| Inoviridae | Inovirus | Bacteria | ssDNA |
| Intestiviridae | Dabirmavirus | Bacteria | dsDNA |
| Intestiviridae | Delmidovirus | Bacteria | dsDNA |
| Intestiviridae | Diorhovirus | Bacteria | dsDNA |
| Intestiviridae | Drivevirus | Bacteria | dsDNA |
| Intestiviridae | Hacihdavirus | Bacteria | dsDNA |
| Intestiviridae | Jahgtovirus | Bacteria | dsDNA |
| Intestiviridae | Whopevirus | Bacteria | dsDNA |
| Intestiviridae | Wotdevirus | Bacteria | dsDNA |
| Iridoviridae | Lymphocystivirus | Fish | dsDNA |
| Iridoviridae | Chloriridovirus | Insect | dsDNA |
| Iridoviridae | Iridovirus | Insect | dsDNA |
| Itzamnaviridae | Pletoitzamnavirus | Archaea | dsDNA |
| Kyanoviridae | Mazuvirus | Bacteria | dsDNA |
| Kyanoviridae | Salacisavirus | Bacteria | dsDNA |
| Kyanoviridae | Sokavirus | Bacteria | dsDNA |
| Lispiviridae | Arlivirus | Insect; Nematode | ss-RNA |
| Lispiviridae | Copasivirus | Insect; Nematode | ss-RNA |
| Lispiviridae | Stylovirus | Insect; Nematode | ss-RNA |
| Lispiviridae | Supelovirus | Insect; Nematode | ss-RNA |
| Lispiviridae | Usmuvirus | Insect; Nematode | ss-RNA |
| Marnaviridae | Labyrnavirus | Protist | ss+RNA |
| Marnaviridae | Locarnavirus | Protist | ss+RNA |
| Marnaviridae | Marnavirus | Protist | ss+RNA |
| Marnaviridae | Salisharnavirus | Protist | ss+RNA |
| Marnaviridae | Sogarnavirus | Protist | ss+RNA |
| Marseilleviridae | Marseillevirus | Protist | dsDNA |
| Mayoviridae | Pteridovirus | Plants | ss+RNA |
| Medioniviridae | Turrinivirus | Invertebrates | ss+RNA |
| Mesoniviridae | Alphamesonivirus | Insect | ss+RNA |
| Mesoniviridae | Tocinivirus | Insect | ss+RNA |
| Mesyanzhinovviridae | Abidjanvirus | Bacteria | dsDNA |
| Microviridae | Microvirus | Bacteria | ssDNA |
| Microviridae | Sinsheimervirus | Bacteria | ssDNA |
| Mimiviridae | Catovirus | Protist | dsDNA |
| Mimiviridae | Klosneuvirus | Protist | dsDNA |
| Mimiviridae | Mimivirus | Protist | dsDNA |
| Mimiviridae | Moumouvirus | Protist | dsDNA |
| Mimiviridae | Theiavirus | Protist | dsDNA |
| Mimiviridae | Tupanvirus | Protist | dsDNA |
| Mimiviridae | Yasminevirus | Protist | dsDNA |
| Mitoviridae | Duamitovirus | Fungi | ss+RNA |
| Mitoviridae | Mitovirus | Fungi | ss+RNA |
| Mymonaviridae | Botrytimonavirus | Fungi | ss-RNA |
| Mymonaviridae | Penicillimonavirus | Fungi | ss-RNA |
| Narnaviridae | Narnavirus | Fungi | ss+RNA |
| Nimaviridae | Whispovirus | Invertebrates | dsDNA |
| Nodaviridae | Betanodavirus | Fish | ss+RNA |
| Nodaviridae | Alphanodavirus | Insect; Vertebrates | ss+RNA |
| Noraviridae | Orthonoravirus | Insect | ss+RNA |
| Nyamiviridae | Formivirus | Ecdysozoa; Birds | ss-RNA |
| Nyamiviridae | Tapwovirus | Ecdysozoa; Birds | ss-RNA |
| Orthoherpesviridae | Quwivirus | Vertebrate | dsDNA |
| Orthoherpesviridae | Proboscivirus | Vertebrate | dsDNA |
| Orthoherpesviridae | Rhadinovirus | Vertebrate | dsDNA |
| Orthoherpesviridae | Cytomegalovirus | Vertebrate | dsDNA |
| Pachyviridae | Baltivirus | Bacteria | dsDNA |
| Paramyxoviridae | Henipavirus | Vertebrate | ss-RNA |
| Paramyxoviridae | Jeilongvirus | Vertebrate | ss-RNA |
| Partitiviridae | Alphapartitivirus | Plants; Fungi; Protozoa | dsDNA |
| Partitiviridae | Betapartitivirus | Plants; Fungi; Protozoa | dsDNA |
| Partitiviridae | Deltapartitivirus | Plants; Fungi; Protozoa | dsDNA |
| Partitiviridae | Gammapartitivirus | Plants; Fungi; Protozoa | dsDNA |
| Partitiviridae | Cryspovirus | Protist | dsDNA |
| Parvoviridae | Ambidensovirus | Insect | ssDNA |
| Parvoviridae | Aquambidensovirus | Insect | ssDNA |
| Parvoviridae | Blattambidensovirus | Insect | ssDNA |
| Parvoviridae | Brevidensovirus | Insect | ssDNA |
| Parvoviridae | Brevihamaparvovirus | Insect | ssDNA |
| Parvoviridae | Chaphamaparvovirus | Insect | ssDNA |
| Parvoviridae | Diciambidensovirus | Insect | ssDNA |
| Parvoviridae | Iteradensovirus | Insect | ssDNA |
| Parvoviridae | Muscodensovirus | Insect | ssDNA |
| Parvoviridae | Pefuambidensovirus | Insect | ssDNA |
| Parvoviridae | Protoambidensovirus | Insect | ssDNA |
| Parvoviridae | Scindoambidensovirus | Insect | ssDNA |
| Parvoviridae | Tetuambidensovirus | Insect | ssDNA |
| Parvoviridae | Chapparvovirus | Vertebrate | ssDNA |
| Parvoviridae | Dependoparvovirus | Vertebrate | ssDNA |
| Parvoviridae | Protoparvovirus | Vertebrate | ssDNA |
| Parvoviridae | Bocaparvovirus | Vertebrate | ssDNA |
| Peduoviridae | Bielevirus | Bacteria | dsDNA |
| Peduoviridae | Eganvirus | Bacteria | dsDNA |
| Peduoviridae | Peduovirus | Bacteria | dsDNA |
| Peduoviridae | Quadragintavirus | Bacteria | dsDNA |
| Peduoviridae | Reginaelenavirus | Bacteria | dsDNA |
| Peduoviridae | Seongnamvirus | Bacteria | dsDNA |
| Peribunyaviridae | Orthobunyavirus | Insect; Vertebrates | ss-RNA |
| Permutotetraviridae | Alphapermutotetravirus | Lepidoptera | ss+RNA |
| Phasmaviridae | Orthophasmavirus | Insect | ss-RNA |
| Phenuiviridae | Ixovirus | Insect | ss-RNA |
| Phenuiviridae | Phlebovirus | Insect; Vertebrates | ss-RNA |
| Phenuiviridae | Coguvirus | Plants | ss-RNA |
| Phenuiviridae | Tenuivirus | Plants | ss-RNA |
| Phycodnaviridae | Chlorovirus | Algae | dsDNA |
| Phycodnaviridae | Prasinovirus | Algae | dsDNA |
| Picobirnaviridae | Orthopicobirnavirus | Unclear; Vertebrate; Bacteria | dsRNA |
| Picobirnaviridae | Picobirnavirus | Unclear; Vertebrate; Bacteria | dsRNA |
| Picornaviridae | Hepatovirus | Vertebrate | ss+RNA |
| Picornaviridae | Cardiovirus | Vertebrate | ss+RNA |
| Picornaviridae | Dicipivirus | Vertebrate | ss+RNA |
| Picornaviridae | Enterovirus | Vertebrate | ss+RNA |
| Picornaviridae | Hunnivirus | Vertebrate | ss+RNA |
| Picornaviridae | Kobuvirus | Vertebrate | ss+RNA |
| Picornaviridae | Malagasivirus | Vertebrate | ss+RNA |
| Picornaviridae | Mupivirus | Vertebrate | ss+RNA |
| Picornaviridae | Parechovirus | Vertebrate | ss+RNA |
| Picornaviridae | Pasivirus | Vertebrate | ss+RNA |
| Picornaviridae | Rosavirus | Vertebrate | ss+RNA |
| Picornaviridae | Sapelovirus | Vertebrate | ss+RNA |
| Picornaviridae | Senecavirus | Vertebrate | ss+RNA |
| Picornaviridae | Shanbavirus | Vertebrate | ss+RNA |
| Picornaviridae | Tottorivirus | Vertebrate | ss+RNA |
| Polycipiviridae | Chipolycivirus | Arthropods | ss+RNA |
| Polycipiviridae | Sopolycivirus | Arthropods | ss+RNA |
| Solinviviridae | Invictavirus | Arthropods | ss+RNA |
| Solinviviridae | Nyfulvavirus | Arthropods | ss+RNA |
| Xinmoviridae | Alasvirus | Arthropods | ss-RNA |
| Xinmoviridae | Anphevirus | Arthropods | ss-RNA |
| Xinmoviridae | Gambievirus | Arthropods | ss-RNA |
| Xinmoviridae | Pelmivirus | Arthropods | ss-RNA |
| Polydnaviriformidae | Bracoviriform | Insect | dsDNA |
| Potyviridae | Brambyvirus | Plants | ss+RNA |
| Potyviridae | Potyvirus | Plants | ss+RNA |
| Poxviridae | Alphaentomopoxvirus | Insect | dsDNA |
| Poxviridae | Betaentomopoxvirus | Insect | dsDNA |
| Poxviridae | Molluscipoxvirus | Vertebrate | dsDNA |
| Poxviridae | Orthopoxvirus | Vertebrate | dsDNA |
| Rhabdoviridae | Ohlsrhavirus | Mosquito | ss-RNA |
| Retroviridae | Intracisternal A-particles | Vertebrate | ssRNA-ret |
| Picornaviridae | Ampivirus | Vertebrate; Amphibians | ss+RNA |
| Retroviridae | Alpharetrovirus | Vertebrate | ssRNA-ret |
| Retroviridae | Betaretrovirus | Vertebrate | ssRNA-ret |
| Retroviridae | Deltaretrovirus | Vertebrate | ssRNA-ret |
| Retroviridae | Gammaretrovirus | Vertebrate | ssRNA-ret |
| Retroviridae | Lentivirus | Vertebrate | ssRNA-ret |
| Retroviridae | Simiispumavirus | Vertebrate | ssRNA-ret |
| Rhabdoviridae | Sigmavirus | Diptera | ss-RNA |
| Rhabdoviridae | Curiovirus | Insect | ss-RNA |
| Sedoreoviridae | Orbivirus | Vertebrate; Arthropods | dsRNA |
| Rhabdoviridae | Betanucleorhabdovirus | Plants | ss-RNA |
| Rhabdoviridae | Cytorhabdovirus | Plants | ss-RNA |
| Picornaviridae | Avihepatovirus | Vertebrate; Birds | ss+RNA |
| Rountreeviridae | Negarvirus | Bacteria | dsDNA |
| Salasmaviridae | Harambevirus | Bacteria | dsDNA |
| Salasmaviridae | Salasvirus | Bacteria | dsDNA |
| Sarthroviridae | Macronovirus | Invertebrates | ss+RNA |
| Schitoviridae | Eceepunavirus | Bacteria | dsDNA |
| Schitoviridae | Enquatrovirus | Bacteria | dsDNA |
| Schitoviridae | Gamaleyavirus | Bacteria | dsDNA |
| Schitoviridae | Ithacavirus | Bacteria | dsDNA |
| Schitoviridae | Johnsonvirus | Bacteria | dsDNA |
| Schitoviridae | Kaypoctavirus | Bacteria | dsDNA |
| Schitoviridae | Litunavirus | Bacteria | dsDNA |
| Schitoviridae | Matsuvirus | Bacteria | dsDNA |
| Schitoviridae | Shizishanvirus | Bacteria | dsDNA |
| Schitoviridae | Yonginvirus | Bacteria | dsDNA |
| Secoviridae | Cheravirus | Plants | ss+RNA |
| Secoviridae | Comovirus | Plants | ss+RNA |
| Secoviridae | Nepovirus | Plants | ss+RNA |
| Secoviridae | Waikavirus | Plants | ss+RNA |
| Sedoreoviridae | Rotavirus | Vertebrate | dsRNA |
| Picornaviridae | Grusopivirus | Vertebrate; Birds | ss+RNA |
| Sinhaliviridae | Sinaivirus | Eukaryotes | ss+RNA |
| Solemoviridae | Polemovirus | Plants | ss+RNA |
| Solemoviridae | Polerovirus | Plants | ss+RNA |
| Solemoviridae | Sobemovirus | Plants | ss+RNA |
| Picornaviridae | Tremovirus | Vertebrate; Birds | ss+RNA |
| Poxviridae | Avipoxvirus | Vertebrate; Birds | dsDNA |
| Solspiviridae | Oekfovirus | Prokaryotes | ss+RNA |
| Solspiviridae | Tyrahlevirus | Prokaryotes | ss+RNA |
| Spinareoviridae | Cypovirus | Insect | dsRNA |
| Spinareoviridae | Idnoreovirus | Insect | dsRNA |
| Spinareoviridae | Fijivirus | Plants | dsRNA |
| Stanwilliamsviridae | Karimacvirus | Bacteria | dsDNA |
| Stanwilliamsviridae | Samistivirus | Bacteria | dsDNA |
| Steigviridae | Kahnovirus | Bacteria | dsDNA |
| Steigviridae | Kehishuvirus | Bacteria | dsDNA |
| Steigviridae | Kolpuevirus | Bacteria | dsDNA |
| Steigviridae | Mahstovirus | Bacteria | dsDNA |
| Steigviridae | Pamirivirus | Bacteria | dsDNA |
| Steigviridae | Paundivirus | Bacteria | dsDNA |
| Steigviridae | Pipoluvirus | Bacteria | dsDNA |
| Steigviridae | Wulfhauvirus | Bacteria | dsDNA |
| Steitzviridae | Widsokivirus | Prokaryotes | ss+RNA |
| Straboviridae | Angelvirus | Bacteria | dsDNA |
| Straboviridae | Biquartavirus | Bacteria | dsDNA |
| Straboviridae | Ceceduovirus | Bacteria | dsDNA |
| Straboviridae | Chrysonvirus | Bacteria | dsDNA |
| Straboviridae | Cinqassovirus | Bacteria | dsDNA |
| Straboviridae | Dhakavirus | Bacteria | dsDNA |
| Straboviridae | Gaprivervirus | Bacteria | dsDNA |
| Straboviridae | Gelderlandvirus | Bacteria | dsDNA |
| Straboviridae | Gualtarvirus | Bacteria | dsDNA |
| Straboviridae | Jiaodavirus | Bacteria | dsDNA |
| Straboviridae | Kanagawavirus | Bacteria | dsDNA |
| Straboviridae | Karamvirus | Bacteria | dsDNA |
| Straboviridae | Krischvirus | Bacteria | dsDNA |
| Straboviridae | Lazarusvirus | Bacteria | dsDNA |
| Straboviridae | Moonvirus | Bacteria | dsDNA |
| Straboviridae | Mosigvirus | Bacteria | dsDNA |
| Straboviridae | Mosugukvirus | Bacteria | dsDNA |
| Straboviridae | Mylasvirus | Bacteria | dsDNA |
| Straboviridae | Pseudotevenvirus | Bacteria | dsDNA |
| Straboviridae | Roskildevirus | Bacteria | dsDNA |
| Straboviridae | Schizotequatrovirus | Bacteria | dsDNA |
| Straboviridae | Slopekvirus | Bacteria | dsDNA |
| Straboviridae | Tegunavirus | Bacteria | dsDNA |
| Straboviridae | Tequatrovirus | Bacteria | dsDNA |
| Straboviridae | Tulanevirus | Bacteria | dsDNA |
| Straboviridae | Winklervirus | Bacteria | dsDNA |
| Suoliviridae | Aurodevirus | Bacteria | dsDNA |
| Suoliviridae | Birpovirus | Bacteria | dsDNA |
| Suoliviridae | Blohavirus | Bacteria | dsDNA |
| Suoliviridae | Buchavirus | Bacteria | dsDNA |
| Suoliviridae | Buorbuivirus | Bacteria | dsDNA |
| Suoliviridae | Cacepaovirus | Bacteria | dsDNA |
| Suoliviridae | Canhaevirus | Bacteria | dsDNA |
| Suoliviridae | Cohcovirus | Bacteria | dsDNA |
| Suoliviridae | Culoivirus | Bacteria | dsDNA |
| Picornaviridae | Potamipivirus | Vertebrate; Eel; Fish | ss+RNA |
| Tolecusatellitidae | Betasatellite | Plants | ssDNA |
| Tombusviridae | Alphanecrovirus | Plants | ss+RNA |
| Tombusviridae | Betanecrovirus | Plants | ss+RNA |
| Tombusviridae | Luteovirus | Plants | ss+RNA |
| Tombusviridae | Machlomovirus | Plants | ss+RNA |
| Tombusviridae | Pelarspovirus | Plants | ss+RNA |
| Tombusviridae | Tombusvirus | Plants | ss+RNA |
| Tombusviridae | Tralespevirus | Plants | ss+RNA |
| Tombusviridae | Umbravirus | Plants | ss+RNA |
| Tospoviridae | Orthotospovirus | Plants | ss-RNA |
| Totiviridae | Totivirus | Fungi | dsRNA |
| Totiviridae | Victorivirus | Fungi | dsRNA |
| Tymoviridae | Maculavirus | Plants | ss+RNA |
| Tymoviridae | Marafivirus | Plants | ss+RNA |
| Tymoviridae | Tymovirus | Plants | ss+RNA |
| Vilyaviridae | Andurilvirus | Protozoa | ssDNA |
| Picornaviridae | Limnipivirus | Vertebrate; Fish | ss+RNA |
| Retroviridae | Epsilonretrovirus | Vertebrate; Fish | ssRNA-ret |
| Togaviridae | Alphavirus | Vertebrate; Invertebrate | ss+RNA |
| Rhabdoviridae | Ephemerovirus | Vertebrate; mosquito | ss-RNA |
| Zierdtviridae | Ceetrepovirus | Bacteria | dsDNA |
| Spinareoviridae | Orthoreovirus | Vertebrate | dsRNA |
| Pneumoviridae | Orthopneumovirus | Vertebrate | ss-RNA |
| Orthomyxoviridae | Betainfluenzavirus | Vertebrate | ss-RNA |

| **Table S3. RPM normalized per individuals in each pool for each viral family and genera** | | | | | | |  |  |  |  |
| --- | --- | --- | --- | --- | --- | --- | --- | --- | --- | --- |
| **Family/ Genus** | **Isle of May** | **WrEN** | **Skokholm Island Sep-Oct** | **Skokholm Island Apri-May** | **Wytham Jan-Mar 2022** | **Wytham Nov-Dec 2021** | **Wytham Jul-Aug 2024** | **Wytham May-Jun 2024** | **Wytham Nov-Dec 2024** | **Wytham Sep-Oct 2024** |
| **Ackermannviridae** | **0.0614** | **0.0324** | **0.1739** | **0.2165** | **0.1758** |  | **0.8271** | **0.0776** | **0.4690** | **0.0284** |
| NA | 0.0614 | 0.0324 | 0.1739 | 0.2165 | 0.1758 |  | 0.8271 | 0.0776 | 0.4690 | 0.0284 |
| **Adenoviridae** | **0.0409** | **0.1488** | **0.0580** | **0.0573** | **0.1055** | **0.0498** |  | **0.0846** |  | **0.0410** |
| Mastadenovirus | 0.0409 | 0.1488 | 0.0580 | 0.0573 | 0.1055 | 0.0498 |  | 0.0846 |  | 0.0410 |
| **Allomimiviridae** | **0.1526** |  |  |  |  |  |  |  |  |  |
| Heliosvirus | 0.1526 |  |  |  |  |  |  |  |  |  |
| **Alphatetraviridae** |  |  | **25.7952** |  |  |  |  |  |  |  |
| Omegatetravirus |  |  | 25.7952 |  |  |  |  |  |  |  |
| **Amalgaviridae** |  |  | **0.0711** |  | **0.0492** |  |  |  |  |  |
| Amalgavirus |  |  | 0.0369 |  |  |  |  |  |  |  |
| NA |  |  | 0.0343 |  |  |  |  |  |  |  |
| Zybavirus |  |  |  |  | 0.0492 |  |  |  |  |  |
| **Aspiviridae** |  |  |  |  |  |  |  |  |  | **0.1639** |
| Ophiovirus |  |  |  |  |  |  |  |  |  | 0.1639 |
| **Astroviridae** | **242.8136** | **24.8661** | **18.4828** | **54.7490** | **95.8649** | **73.0722** | **2013.5203** | **97.0804** | **436.8629** | **150.7567** |
| Mamastrovirus | 1.8615 | 1.7479 | 2.5297 | 0.6495 | 20.7975 | 7.7954 | 61.6930 | 4.5211 | 3.6413 | 1.1632 |
| NA | 240.9521 | 23.1182 | 15.9530 | 54.0995 | 75.0675 | 65.2768 | 1951.8273 | 92.5594 | 433.2216 | 149.5935 |
| **Autographiviridae** | **1.0920** | **0.7995** | **1.3755** | **0.8055** | **0.6067** | **1.0198** | **0.0900** | **0.5676** | **0.3066** | **0.4665** |
| Teseptimavirus | 1.0920 | 0.7995 | 1.3755 | 0.8055 | 0.6067 | 1.0198 | 0.0900 | 0.5676 | 0.3066 | 0.4665 |
| **Benyviridae** | **0.2156** |  |  |  |  |  |  |  |  |  |
| Benyvirus | 0.2156 |  |  |  |  |  |  |  |  |  |
| **Betaflexiviridae** | **3.0464** | **0.6354** | **0.2161** | **20.9655** | **0.5117** | **101.3511** | **0.0467** | **0.2573** | **0.1218** | **0.9709** |
| Carlavirus | 2.8198 | 0.6354 | 0.1818 | 20.9655 | 0.4959 | 101.3511 | 0.0277 | 0.2573 | 0.1218 | 0.9709 |
| Foveavirus | 0.2266 |  |  |  | 0.0158 |  |  |  |  |  |
| NA |  |  | 0.0343 |  |  |  | 0.0190 |  |  |  |
| **Birnaviridae** |  | **0.0343** |  |  | **0.1090** | **0.0214** | **0.1696** | **0.1058** | **0.0361** | **0.0284** |
| NA |  | 0.0343 |  |  | 0.1090 | 0.0214 | 0.1696 | 0.1058 | 0.0361 | 0.0284 |
| **Blumeviridae** | **17.3435** |  | **0.3320** | **26.8142** | **0.0967** | **0.0320** |  |  |  |  |
| Konmavirus | 17.3435 |  | 0.3320 | 26.8142 | 0.0440 |  |  |  |  |  |
| Pacehavirus |  |  |  |  |  | 0.0320 |  |  |  |  |
| Shihwivirus |  |  |  |  | 0.0528 |  |  |  |  |  |
| **Bromoviridae** |  | **0.0305** | **0.0184** |  |  | **1.0696** |  | **0.0159** | **0.0271** | **0.2128** |
| Ilarvirus |  | 0.0305 | 0.0184 |  |  | 1.0696 |  | 0.0159 | 0.0271 | 0.2128 |
| **Caliciviridae** | **0.3871** | **0.0477** | **0.0922** | **0.1019** | **0.3605** | **0.0552** | **1.7788** | **0.0388** | **0.0338** | **0.0725** |
| NA |  |  |  | 0.0478 |  |  | 1.7528 |  |  | 0.0221 |
| Norovirus | 0.3871 | 0.0477 | 0.0922 | 0.0541 | 0.3605 | 0.0552 | 0.0260 | 0.0388 | 0.0338 | 0.0504 |
| **Chrysoviridae** |  |  |  |  |  |  |  | **0.3966** |  |  |
| Alphachrysovirus |  |  |  |  |  |  |  | 0.3543 |  |  |
| NA |  |  |  |  |  |  |  | 0.0423 |  |  |
| **Chuviridae** |  |  |  |  |  |  |  |  | **0.0338** |  |
| NA |  |  |  |  |  |  |  |  | 0.0338 |  |
| **Circoviridae** | **0.0425** |  |  |  | **0.0739** |  |  |  |  | **0.0930** |
| Circovirus | 0.0220 |  |  |  |  |  |  |  |  | 0.0930 |
| NA | 0.0205 |  |  |  | 0.0739 |  |  |  |  |  |
| **Closteroviridae** |  |  |  | **31.1856** |  |  |  |  |  |  |
| Crinivirus |  |  |  | 31.1856 |  |  |  |  |  |  |
| **Coronaviridae** | **189.0979** | **0.8148** | **1.0409** | **0.6559** | **1.1448** | **19.0080** | **0.4758** | **0.6839** | **0.5298** | **0.8432** |
| Betacoronavirus | 189.0979 | 0.8148 | 1.0409 | 0.6559 | 1.1448 | 0.8970 | 0.4758 | 0.6839 | 0.5298 | 0.8432 |
| NA |  |  |  |  |  | 18.1110 |  |  |  |  |
| **Cystoviridae** | **5.5404** |  |  | **1.7734** |  |  |  |  |  |  |
| Cystovirus | 1.1377 |  |  | 1.7734 |  |  |  |  |  |  |
| NA | 4.4027 |  |  |  |  |  |  |  |  |  |
| **Dicistroviridae** | **2.6514** | **5.8869** | **2.0238** | **89.8348** | **1.0498** | **2.3475** | **0.0536** | **0.0476** | **0.0248** | **0.2096** |
| Aparavirus |  |  | 0.1950 |  |  |  | 0.0398 |  |  | 0.0268 |
| Cripavirus | 0.0362 | 2.6868 | 0.0843 | 3.5500 | 0.0756 | 0.0819 |  | 0.0353 | 0.0248 | 0.0410 |
| NA | 2.6152 | 3.2001 | 1.7445 | 73.4222 | 0.9742 | 2.2657 | 0.0138 | 0.0123 |  | 0.1419 |
| Triatovirus |  |  |  | 12.8626 |  |  |  |  |  |  |
| **Endornaviridae** |  |  | **0.3584** |  |  |  |  |  |  |  |
| Alphaendornavirus | |  | 0.2293 |  |  |  |  |  |  |  |
| NA |  |  | 0.1291 |  |  |  |  |  |  |  |
| **Fiersviridae** | **64.6345** |  | **0.0975** | **0.3534** | **40.7403** | **72.1788** | **91.1899** | **17.6260** | **311.8436** | **287.5755** |
| Emesvirus | 0.0551 |  |  |  |  | 0.0409 |  |  |  |  |
| NA | 64.5794 |  | 0.0975 | 0.3534 | 40.7403 | 72.1378 | 90.9338 | 17.6260 | 311.8436 | 287.5755 |
| Qubevirus |  |  |  |  |  |  | 0.2561 |  |  |  |
| **Fimoviridae** |  |  |  | **0.1528** |  |  |  |  |  |  |
| Emaravirus |  |  |  | 0.1528 |  |  |  |  |  |  |
| **Flaviviridae** |  |  | **0.0606** |  |  |  |  | **0.0582** |  |  |
| NA |  |  | 0.0606 |  |  |  |  | 0.0582 |  |  |
| **Grimontviridae** |  |  |  |  |  |  | **0.0138** |  |  |  |
| Privateervirus |  |  |  |  |  |  | 0.0138 |  |  |  |
| **Hepeviridae** | **0.0551** | **0.1088** | **0.1001** | **0.0796** | **0.0510** | **0.0943** | **0.0588** | **0.0635** | **0.2863** | **0.0646** |
| NA | 0.0551 | 0.1088 | 0.1001 | 0.0796 | 0.0510 | 0.0943 | 0.0588 | 0.0635 | 0.2863 | 0.0646 |
| **Herelleviridae** | **0.0393** | **0.3874** | **0.4032** | **16.4604** | **0.1934** |  | **0.1921** | **0.0141** | **0.2999** |  |
| NA | 0.0393 | 0.3874 | 0.4032 | 16.4604 | 0.1934 |  | 0.1921 | 0.0141 | 0.2999 |  |
| **Iflaviridae** | **1.4791** | **0.3912** | **0.8564** | **112.1693** | **1.6582** | **0.3346** | **0.1869** | **1.3554** |  | **0.2821** |
| Iflavirus | 0.0268 | 0.0992 |  | 12.1909 |  | 0.1584 |  |  |  |  |
| NA | 1.4524 | 0.2920 | 0.8564 | 99.9784 | 1.6582 | 0.1762 | 0.1869 | 1.3554 |  | 0.2821 |
| **Inoviridae** | **5.0715** | **2.8490** | **4.4455** | **6.2498** | **1.3540** | **6.1260** | **1.2735** | **2.5505** | **1.2784** | **3.3887** |
| Inovirus | 0.2203 | 0.0649 | 0.0632 | 0.0350 |  | 0.0125 |  | 0.2009 |  |  |
| NA | 4.8512 | 2.7841 | 4.3822 | 6.2148 | 1.3540 | 6.1135 | 1.2735 | 2.3495 | 1.2784 | 3.3887 |
| **Intestiviridae** |  | **0.4103** |  |  | **4.6389** | **0.7244** | **3.0990** | **4.9300** | **0.6922** | **1.4690** |
| Dabirmavirus |  |  |  |  |  |  |  | 0.1040 |  |  |
| Fohxhuevirus |  |  |  |  |  |  | 0.1523 |  |  |  |
| Whopevirus |  | 0.4103 |  |  | 4.1465 | 0.6870 | 2.2390 | 1.3502 | 0.6155 | 1.1695 |
| Wotdevirus |  |  |  |  | 0.4924 | 0.0374 | 0.7077 | 3.4758 | 0.0767 | 0.2995 |
| **Kitaviridae** |  |  |  |  |  | **0.1103** |  |  |  |  |
| NA |  |  |  |  |  | 0.1103 |  |  |  |  |
| **Lispiviridae** |  |  |  |  |  |  |  |  |  | **2.9301** |
| Arlivirus |  |  |  |  |  |  |  |  |  | 2.9301 |
| **Marnaviridae** | **10.6969** | **0.3645** | **0.1186** | **5.4348** | **0.0844** | **0.0498** | **0.0242** | **0.0335** | **0.1668** | **0.0457** |
| Bacillarnavirus | 0.0157 |  |  | 0.0509 |  |  |  |  |  |  |
| Locarnavirus | 3.3988 | 0.0153 |  |  |  |  |  |  |  |  |
| Marnavirus | 0.0456 |  |  | 0.1496 |  |  |  |  |  |  |
| NA | 0.2864 |  | 0.0184 | 4.9604 | 0.0475 | 0.0214 |  |  |  |  |
| Salisharnavirus | 0.2250 |  |  | 0.1847 |  |  |  |  |  |  |
| Sogarnavirus | 6.7253 | 0.3492 | 0.1001 | 0.0891 | 0.0369 | 0.0285 | 0.0242 | 0.0335 | 0.1668 | 0.0457 |
| **Mayoviridae** |  |  |  |  |  |  | **0.1073** | **0.0987** |  | **0.0189** |
| Idaeovirus |  |  |  |  |  |  | 0.1073 | 0.0987 |  | 0.0189 |
| **Microviridae** | **3.3815** | **0.3168** | **6.5219** | **7.0808** | **1.1307** | **0.4147** | **0.3564** | **0.5746** | **0.3021** | **0.5359** |
| Microvirus | 0.6247 | 0.0439 | 0.5824 | 0.1305 | 0.1108 | 0.1210 | 0.0225 | 0.2150 | 0.0947 |  |
| NA | 2.7568 | 0.2729 | 5.9396 | 6.9503 | 1.0199 | 0.2937 | 0.3340 | 0.3596 | 0.2074 | 0.5359 |
| **Mitoviridae** | **18.4056** | **0.6125** | **45.2424** | **625.7105** | **1.2028** | **9.4417** | **0.8859** | **8.3406** | **1.5850** | **2.3343** |
| Duamitovirus | 0.1605 |  |  | 0.0987 |  |  |  |  |  |  |
| Mitovirus | 0.2124 | 0.5553 |  |  |  | 0.3097 | 0.0277 | 6.1127 | 0.0451 |  |
| NA | 18.0327 | 0.0572 | 45.2214 | 625.6118 | 1.2028 | 9.1320 | 0.8582 | 2.2279 | 1.5399 | 2.3343 |
| Unuamitovirus |  |  | 0.0211 |  |  |  |  |  |  |  |
| **NA** | **2312.5836** | **3819.8301** | **3279.5059** | **6377.4341** | **1431.6538** | **2844.8906** | **2458.0909** | **3310.4444** | **2012.6846** | **2947.5434** |
| Bievrevirus | 0.0252 | 0.0248 | 0.0501 | 0.0223 | 0.0422 | 0.0249 | 0.0173 | 0.0159 |  | 0.0378 |
| Bingvirus |  |  |  |  |  | 0.0142 |  |  |  |  |
| Casadabanvirus | 0.2014 | 0.1450 | 0.1818 | 0.3407 | 0.3218 | 0.2260 | 0.1990 | 0.2503 | 0.1849 | 0.0898 |
| Firehammervirus |  |  | 0.5903 |  |  |  |  |  |  |  |
| Fletchervirus |  |  | 0.0448 | 0.2897 |  |  |  |  |  | 0.2443 |
| Kenoshavirus |  | 0.0153 |  |  |  |  |  |  |  |  |
| Kungbxnavirus | 0.8324 |  |  |  |  |  |  |  |  |  |
| Lambdavirus | 0.1306 | 0.2996 | 0.4084 |  | 0.3447 | 0.2563 |  |  |  | 0.1718 |
| Lederbergvirus |  |  |  |  | 0.1688 | 0.1335 |  |  |  | 0.0788 |
| Mieseafarmvirus |  |  |  |  | 0.0334 |  |  |  |  |  |
| NA | 2311.3940 | 3819.3015 | 3276.3464 | 6376.4249 | 1430.6937 | 2844.2018 | 2457.8746 | 3310.1412 | 2012.4997 | 2946.9208 |
| Sextaecvirus |  |  |  |  |  |  |  | 0.0247 |  |  |
| Shirahamavirus |  |  |  |  |  |  |  | 0.0123 |  |  |
| Takahashivirus |  | 0.0439 | 1.7787 |  |  | 0.0178 |  |  |  |  |
| Thornevirus |  |  | 0.1054 | 0.3566 | 0.0492 | 0.0160 |  |  |  |  |
| **Narnaviridae** | **54.4647** | **12.0238** | **7.4943** | **2.9610** | **6.2426** | **27.4459** | **5.8156** | **48.2811** | **14.4502** | **14.8378** |
| NA | 53.1005 | 11.7108 | 7.4943 | 2.8750 | 5.9507 | 27.4459 | 5.8156 | 48.2811 | 14.4502 | 13.1419 |
| Narnavirus | 1.3643 | 0.3129 |  | 0.0860 | 0.2919 |  |  |  |  | 1.6959 |
| **Nodaviridae** | **0.0362** | **41.3132** | **37.6243** | **44.1278** | **0.3447** | **0.4912** | **0.4689** | **1.8366** | **0.1195** | **0.1214** |
| Alphanodavirus |  | 0.1030 |  |  |  |  |  | 0.0388 |  |  |
| NA | 0.0362 | 41.2101 | 37.6243 | 44.1278 | 0.3447 | 0.4912 | 0.4689 | 1.7979 | 0.1195 | 0.1214 |
| **Orthoherpesviridae** | |  |  |  |  |  |  | **0.0212** |  |  |
| Rhadinovirus |  |  |  |  |  |  |  | 0.0212 |  |  |
| **Paramyxoviridae** |  |  |  |  | **1.1993** | **0.0819** | **0.1851** |  |  |  |
| Jeilongvirus |  |  |  |  | 0.0264 |  |  |  |  |  |
| NA |  |  |  |  | 1.1729 | 0.0819 | 0.1851 |  |  |  |
| **Partitiviridae** | **14.6449** | **6.4746** | **51.9857** | **15.0977** | **9.4289** | **4.4263** | **4.7688** | **12.0262** | **9.6297** | **7.7215** |
| Alphapartitivirus | 0.3808 | 0.2328 | 0.3294 | 0.2356 | 0.3025 | 0.2509 | 0.1505 | 0.1868 | 0.1353 | 0.2348 |
| Betapartitivirus | 3.6207 |  |  |  | 0.0141 |  | 1.8895 | 2.4641 |  |  |
| Cryspovirus | 2.0031 | 0.4790 | 0.4374 | 0.3852 | 0.6260 | 0.2474 | 0.1557 | 0.8161 | 0.1826 | 0.3389 |
| Deltapartitivirus |  |  | 0.0632 |  |  |  |  |  |  |  |
| NA | 8.6403 | 5.7629 | 51.1556 | 14.4768 | 8.4864 | 3.9280 | 2.5730 | 8.5592 | 9.3118 | 7.1478 |
| **Parvoviridae** |  |  | **0.0659** |  |  |  |  |  |  |  |
| Bocaparvovirus |  |  | 0.0659 |  |  |  |  |  |  |  |
| **Peribunyaviridae** |  |  |  | **1.7161** |  |  |  |  |  |  |
| NA |  |  |  | 1.7161 |  |  |  |  |  |  |
| **Permutotetraviridae** | | **0.7957** |  | **0.2611** | **0.0528** | **2.5024** |  |  |  |  |
| NA |  | 0.7957 |  | 0.2611 | 0.0528 | 2.5024 |  |  |  |  |
| **Phasmaviridae** | **0.1322** | **0.0954** | **0.1502** | **0.1433** | **0.3570** | **2.7747** | **0.0623** | **0.5552** | **0.0902** | **0.0977** |
| NA | 0.1322 | 0.0954 | 0.1502 | 0.1433 | 0.3570 | 0.2065 | 0.0623 | 0.0881 | 0.0902 | 0.0977 |
| Orthophasmavirus | |  |  |  |  | 2.5682 |  | 0.4671 |  |  |
| **Phenuiviridae** | **2.5271** | **0.1946** |  | **0.2356** | **2.9472** | **0.0925** | **0.0173** | **0.6557** | **0.0225** |  |
| Goukovirus |  |  |  |  | 2.8681 |  |  |  |  |  |
| Laulavirus |  |  |  |  |  | 0.0641 |  |  |  |  |
| Mobuvirus |  |  |  | 0.0828 |  |  |  |  |  |  |
| NA |  | 0.1946 |  | 0.1528 | 0.0791 | 0.0285 |  | 0.6557 | 0.0225 |  |
| Phlebovirus | 2.5271 |  |  |  |  |  | 0.0173 |  |  |  |
| **Phycodnaviridae** | **0.0189** |  |  |  | **0.0422** |  |  |  |  |  |
| Chlorovirus |  |  |  |  | 0.0422 |  |  |  |  |  |
| NA | 0.0189 |  |  |  |  |  |  |  |  |  |
| **Picobirnaviridae** | **264.2027** | **347.8778** | **243.4169** | **757.9824** | **1099.0105** | **914.6140** | **653.4537** | **927.4125** | **14245.4174** | **1007.9823** |
| NA | 59.6275 | 108.0153 | 68.4131 | 83.6804 | 183.8185 | 90.4820 | 135.6263 | 245.9107 | 84.8253 | 71.4403 |
| Orthopicobirnavirus | 0.2486 | 0.0324 |  |  | 1.2784 | 0.0925 |  |  |  | 0.0205 |
| Picobirnavirus | 204.3265 | 239.8301 | 175.0038 | 674.3020 | 913.9136 | 824.0395 | 517.8274 | 681.5018 | 14160.5922 | 936.5215 |
| **Picornaviridae** | **99.7369** | **2.1239** | **27.8533** | **383.5680** | **52.6118** | **9.1730** | **59.3450** | **45.3834** | **3.1520** | **198.4492** |
| Bopivirus |  |  |  |  |  |  | 0.0658 |  |  |  |
| Cardiovirus | 6.9582 | 0.0630 | 26.7887 | 380.8553 | 0.0985 | 0.5126 | 7.5788 | 15.3699 | 0.0496 | 0.0835 |
| Enterovirus | 1.8300 |  |  |  |  |  |  |  |  |  |
| Fipivirus |  |  |  |  |  | 0.0836 |  |  |  |  |
| Hunnivirus |  |  |  |  | 26.6690 |  |  |  |  | 0.0142 |
| Kobuvirus | 6.2894 |  |  |  | 0.3517 |  |  |  |  |  |
| Limnipivirus |  | 0.3492 |  |  |  |  |  |  | 0.2277 |  |
| Mosavirus |  |  | 0.1001 |  |  |  |  |  |  |  |
| Mupivirus | 0.1212 | 0.1183 | 0.1080 | 0.0891 | 20.8274 | 0.1175 |  | 0.0776 | 0.0654 | 0.0883 |
| NA | 0.6971 | 1.1640 | 0.6641 | 2.3274 | 4.3241 | 8.2653 | 0.8842 | 29.7826 | 2.6763 | 197.7683 |
| Rabovirus | 83.6805 | 0.0477 |  | 0.0478 | 0.1319 | 0.0427 | 0.0260 | 0.0388 | 0.0406 | 0.3420 |
| Sapelovirus | 0.1605 | 0.3816 | 0.1924 | 0.1592 | 0.1671 | 0.1513 | 50.7902 | 0.1146 | 0.0924 | 0.1529 |
| Senecavirus |  |  |  | 0.0891 |  |  |  |  |  |  |
| Sicinivirus |  |  |  |  | 0.0422 |  |  |  |  |  |
| **Polycipiviridae** | **2.1416** |  | **4.5482** | **93.6840** |  | **0.0516** |  |  |  |  |
| NA | 2.1416 |  | 4.5482 | 93.6171 |  | 0.0516 |  |  |  |  |
| Sopolycivirus |  |  |  | 0.0669 |  |  |  |  |  |  |
| **Pootjesviridae** |  |  |  |  | **0.0123** | **0.0445** |  |  |  |  |
| Trinifflemingvirus |  |  |  |  | 0.0123 | 0.0445 |  |  |  |  |
| **Potyviridae** | **0.1794** | **2.4006** | **0.8933** | **37.9989** | **0.2444** | **0.1548** | **0.0900** | **0.1463** | **0.1082** | **0.1750** |
| Macluravirus | 0.1794 | 0.1851 | 0.2240 | 5.6895 | 0.2444 | 0.1548 | 0.0900 | 0.1463 | 0.1082 | 0.1750 |
| Potyvirus |  | 2.2155 | 0.6693 | 32.3094 |  |  |  |  |  |  |
| **Poxviridae** |  |  |  |  | **0.2937** |  |  |  | **0.3720** |  |
| Alphaentomopoxvirus | |  |  |  | 0.2937 |  |  |  | 0.3720 |  |
| **Qinviridae** |  |  |  |  |  |  | **0.0208** |  |  |  |
| NA |  |  |  |  |  |  | 0.0208 |  |  |  |
| **Retroviridae** | **0.6326** | **0.1985** | **0.8986** | **1.3977** | **0.0281** | **0.2011** |  | **0.0282** | **0.0451** | **0.1403** |
| Betaretrovirus | 0.0976 | 0.1985 | 0.1713 | 0.0382 |  | 0.1691 |  | 0.0282 |  | 0.1403 |
| Gammaretrovirus | 0.5350 |  | 0.7273 | 1.3595 | 0.0281 | 0.0320 |  |  | 0.0451 |  |
| **Schitoviridae** |  |  |  |  | **0.0334** | **0.0142** | **0.1263** |  |  | **0.0993** |
| Cbunavirus |  |  |  |  |  |  | 0.0156 |  |  |  |
| Pacinivirus |  |  |  |  | 0.0334 | 0.0142 | 0.0606 |  |  | 0.0599 |
| Penintadodekavirus | |  |  |  |  |  | 0.0502 |  |  | 0.0394 |
| **Secoviridae** | **1.2226** | **0.2423** |  | **10.0864** |  | **4.9407** | **0.0450** |  |  | **4.9365** |
| Fabavirus |  |  |  | 6.6446 |  |  |  |  |  |  |
| NA |  |  |  |  |  |  | 0.0450 |  |  |  |
| Nepovirus |  | 0.2252 |  | 3.3844 |  | 4.9407 |  |  |  | 4.9365 |
| Torradovirus | 1.2226 |  |  |  |  |  |  |  |  |  |
| Waikavirus |  | 0.0172 |  | 0.0573 |  |  |  |  |  |  |
| **Sedoreoviridae** | **0.2785** |  | **3.0778** | **6.1671** |  |  |  |  |  |  |
| Orbivirus | 0.2785 |  | 3.0778 | 6.1671 |  |  |  |  |  |  |
| **Sinhaliviridae** | **0.3651** |  |  | **1.1303** | **0.0721** |  |  |  |  |  |
| Sinaivirus | 0.3651 |  |  | 1.1303 | 0.0721 |  |  |  |  |  |
| **Solemoviridae** | **7.7229** | **1.0820** | **4.0265** | **11.6560** | **0.0897** | **0.0925** |  |  | **0.1759** |  |
| NA | 0.4013 | 0.4923 | 4.0265 | 11.6560 | 0.0176 | 0.0427 |  |  | 0.1759 |  |
| Polerovirus | 6.9959 |  |  |  |  |  |  |  |  |  |
| Sobemovirus | 0.3257 | 0.5896 |  |  | 0.0721 | 0.0498 |  |  |  |  |
| **Solinviviridae** | **0.2156** | **0.0477** | **0.2240** | **0.3056** | **0.2392** | **0.2634** | **455.1135** | **0.1833** | **0.1082** | **0.1986** |
| NA | 0.2156 | 0.0477 | 0.2240 | 0.3056 | 0.2392 | 0.2634 | 455.1135 | 0.1833 | 0.1082 | 0.1986 |
| **Spinareoviridae** | **0.3100** | **0.2481** | **0.4322** | **134.3701** | **0.4185** | **2.6163** | **0.1246** | **10.1737** | **0.1330** | **0.1560** |
| Cypovirus | 0.1715 | 0.2481 | 0.3531 | 134.3701 | 0.4185 | 2.6163 | 0.1246 | 10.1737 | 0.1330 | 0.1560 |
| Fijivirus |  |  | 0.0791 |  |  |  |  |  |  |  |
| Orthoreovirus | 0.1385 |  |  |  |  |  |  |  |  |  |
| **Steigviridae** | **0.2706** |  |  |  | **0.2198** | **0.0178** | **0.4343** | **0.1022** | **0.0767** | **1.3870** |
| Kahnovirus |  |  |  |  | 0.2005 |  | 0.1055 |  |  | 0.1103 |
| Kehishuvirus | 0.2706 |  |  |  |  |  | 0.2024 |  |  | 0.5438 |
| Mahlunavirus |  |  |  |  |  |  |  |  | 0.0767 | 0.0363 |
| Mahstovirus |  |  |  |  |  |  |  | 0.0723 |  |  |
| Pamirivirus |  |  |  |  |  |  |  | 0.0300 |  | 0.0630 |
| Paundivirus |  |  |  |  | 0.0193 | 0.0178 | 0.0311 |  |  | 0.6336 |
| Pipoluvirus |  |  |  |  |  |  | 0.0952 |  |  |  |
| **Suoliviridae** | **1.0495** |  | **0.1291** | **0.3661** | **0.0563** | **0.0676** |  |  |  |  |
| Afonbuvirus |  |  | 0.0422 |  |  |  |  |  |  |  |
| Aurodevirus |  |  |  | 0.2483 |  |  |  |  |  |  |
| Blohavirus |  |  |  |  | 0.0563 | 0.0676 |  |  |  |  |
| Canhaevirus |  |  | 0.0870 |  |  |  |  |  |  |  |
| Culoivirus | 1.0495 |  |  | 0.1178 |  |  |  |  |  |  |
| **Togaviridae** | **0.0378** |  |  |  |  |  |  |  |  |  |
| Alphavirus | 0.0205 |  |  |  |  |  |  |  |  |  |
| NA | 0.0173 |  |  |  |  |  |  |  |  |  |
| **Tombusviridae** | **1.2541** | **27.2743** | **0.7932** | **70.5981** | **34.0669** | **2.7106** | **106.3959** | **39.0028** | **1.3032** | **4.7284** |
| Alphacarmovirus |  |  | 0.0975 |  |  |  |  |  |  |  |
| Betacarmovirus |  |  |  | 9.9877 |  |  |  |  |  |  |
| Dianthovirus | 0.0205 |  |  | 0.0828 |  |  |  |  |  |  |
| Luteovirus | 0.2156 | 0.5591 |  |  |  |  |  |  |  |  |
| NA | 0.5618 | 26.6160 | 0.6957 | 60.1711 | 34.0669 | 2.7106 | 106.3959 | 39.0028 | 1.3032 | 4.7284 |
| Pelarspovirus |  |  |  | 0.2643 |  |  |  |  |  |  |
| Tombusvirus |  | 0.0782 |  |  |  |  |  |  |  |  |
| Umbravirus | 0.4563 | 0.0210 |  | 0.0923 |  |  |  |  |  |  |
| **Tospoviridae** |  |  |  | **2.0599** |  |  |  |  |  |  |
| Orthotospovirus |  |  |  | 2.0599 |  |  |  |  |  |  |
| **Totiviridae** | **0.0740** | **49.1388** | **0.5376** | **30.0012** | **0.2585** | **0.2189** | **0.4412** | **0.6768** | **0.2187** | **0.3042** |
| NA |  | 0.9694 | 0.3320 | 16.9125 |  | 0.1299 |  | 0.1375 |  | 0.1119 |
| Totivirus | 0.0740 | 48.1694 | 0.2055 | 13.0887 | 0.2585 | 0.0890 | 0.4412 | 0.5041 | 0.2187 | 0.1923 |
| Victorivirus |  |  |  |  |  |  |  | 0.0353 |  |  |
| **Virgaviridae** |  |  | **3.0989** |  |  |  | **0.5260** |  |  | **0.0252** |
| NA |  |  |  |  |  |  |  |  |  | 0.0252 |
| Tobamovirus |  |  | 3.0989 |  |  |  | 0.5260 |  |  |  |

| **Table S4.** Contigs used for phylogenetic analysis with length and metadata | | | | | |  |  |  |
| --- | --- | --- | --- | --- | --- | --- | --- | --- |
| **Sample** | **Contig ID** | **Length (pb)** | **Genera** | **Family** | **Rodent species** | **Site** | **Timepoint** | **Year** |
| WHH_EIDC_MJ24 | k97_182674 | 4288 | Cardiovirus | Picornaviridae | *Mus musculus domesticus* | Isle of May | Winter | 2024 |
| WHH_EIDC_A24 | k97_119087 | 8072 | Cardiovirus | Picornaviridae | *Apodemus sylvaticus* | Wytham | Jul-Aug | 2024 |
| IOM_MM | k97_81986 | 8163 | Cardiovirus | Picornaviridae | *Mus musculus domesticus* | Isle of May | Winter | 2024 |
| SI_MM_SPR22 | k97_142565 | 3192 | Cardiovirus | Picornaviridae | *Mus musculus domesticus* | Skokholm Island | Autumn | 2022 |
| WHH_EIDC_A24 | k97_2405 | 8106 | Sapelovirus | Picornaviridae | *Mus musculus domesticus* | Isle of May | Winter | 2024 |
| RID_WM | k97_168448 | 3101 | Sapelovirus | Picornaviridae | *Apodemus sylvaticus* | Scotland | Sept-Oct | 2024 |
| IOM_MM | k97_149953 | 18110 | Betacoronavirus | Coronaviridae | *Mus musculus domesticus* | Isle of May | Winter | 2024 |
